# Cortical acetylcholine dynamics are organized into recurring functional motifs across layers during self-directed behavior

**DOI:** 10.64898/2026.12.17.774984

**Authors:** Chao Wang, Amulya Harish, Samuel Andrew Hires

**Affiliations:** Neuroscience Graduate Program, University of Southern California, Los Angeles, CA 90089, USA; Department of Neurobiology, University of Southern California, Los Angeles, CA 90089, USA

## Abstract

Information processing in the cortex is streamed through functionally specialized layers, differentially regulated by cognitive demands. Whether neuromodulatory signals exhibit corresponding spatial organization remains unclear. Layer-specific projections from basal forebrain cholinergic neurons suggest that acetylcholine (ACh) signals may differ across cortical depth, but their laminar dynamics during behavior remain poorly understood. Here, we combined microprism imaging of ACh with simultaneous measurements of behavior in awake mice to characterize ACh dynamics across layers of primary somatosensory cortex. We find that ACh signals organized across three functional laminae share a dominant global component, with superimposed recurring spatial motifs. Transitions between these motifs show directional preferences and involve layer-specific changes in ACh fluorescence. Facial motion and pupil fluctuations partially drive these transitions and orchestrate the laminar structure of ACh dynamics. Together, these findings provide a potential basis for layer-specific cholinergic modulation of cortical processing.

## Introduction

Cortical columns are the building blocks of sensory cortices. They span layers that differ in cellular composition^1–3^ and patterns of connectivity^1,4,5^, providing an anatomical basis for specialized roles of different layers in local information processing. These laminar circuits are dynamically regulated. Attention^6,7^ and working memory^7^, for example, modulate neuronal responses differently across cortical depth. Understanding how cortical processing adapts to behavioral demands therefore requires determining how modulatory signals engage the distinct circuits distributed across layers.

Cortical acetylcholine (ACh) is well positioned to contribute to laminar modulation. Its effects on neuronal excitability and synaptic plasticity depend on layer-specific organization of cholinergic receptors and local circuitry^8–10^. Additionally, basal forebrain cholinergic neurons (BFCNs) are topographically organized with outputs of the rostral nuclei preferentially targeting anterior cortex and caudal nuclei targeting posterior cortex^11–14^. These same nuclei receive a gradient of input from distinct but partially overlapping brain areas^15^, suggesting that their input-output circuits differentially route information to downstream targets, including cortical regions. This organizing principle extends to laminar innervation patterns in mouse primary somatosensory cortex (S1), where superficial-projecting cholinergic neurons are enriched in more rostral basal forebrain regions and deep-projecting neurons are biased toward caudal territories^16^. Cortical layers therefore differ both in their sensitivity to ACh and in the origin of their cholinergic inputs.

The significance of this anatomical organization depends on how these cholinergic inputs are recruited during behavior. Cortical ACh fluctuations closely track movements, including locomotion^17–21^, whisking^20,22,23^, and licking^22^, as well as pupil fluctuations associated with arousal^17,18,21,23^. These cholinergic signals are largely synchronous across cortex^20,21^, with spatial variations linked to behavioral state^19^.

Spatially separated BFCN populations also show different behavioral coupling. For example, BFCNs in a rostral nucleus, the horizontal limb of the diagonal band (HDB), more closely track pupil diameter, whereas neurons in caudal nuclei, globus pallidus and substantia innominata (GP/SI), exhibit stronger responses to licking and unconditioned sensory stimuli^23,24^. Together with laminar projection specificity, this functional heterogeneity raises the possibility that movement- and pupil-associated ACh signals have different distributions across cortical depth. Testing this hypothesis requires direct measurements of extracellular ACh across layers, because projection anatomy and BFCN activity alone do not establish cortical ACh activity.

Here, we combined GRAB-ACh4m imaging across cortical depth in S1 through an implanted microprism with simultaneous measurements of facial motion and pupil area in awake, head-fixed mice. This approach allowed us to investigate the spatial profile of ACh dynamics across depth and how it relates to spontaneous behavior. We found that a dominant signal spanning the imaged depth coexisted with five recurring spatial motifs organized across three functional laminae. These spatial variations occurred under distinct signatures of facial motion and pupil fluctuations, which were differentially represented across depth. These findings demonstrate that layer-specific cholinergic dynamics are differentially associated with facial motion and pupil fluctuations and provide an updated framework for studying cholinergic modulation across cortical layers.

## Results

### Coexisting global component and spatial variations in columnar ACh dynamics

We set out to address two linked questions. First, do cholinergic dynamics uniformly fluctuate across cortical layers or do they form distinct laminar patterns? Second, if patterned, what correlates of behavior and brain state influence these patterns? To address the first question, we measured ACh activity across the depth of S1 by imaging GRAB-ACh4m fluorescence through an embedded glass microprism. Functional (n = 9 mice) or non-functional (n = 5 mice) sensors were expressed for three weeks prior to prism implantation by AAV9 injection across five depths (**Figure 1A**). Fluorescence was sufficient for functional imaging in all mice in a vertical imaging range of 90-690 μm from pia (unadjusted for tissue compression), spanning supra- to infragranular layers (see Methods, **Figure 1A**). We also simultaneously tracked facial movement of head-fixed animals through a face camera, and extracted the first facial motion principal component and pupil area using Facemap^25,26^ to index facial motion and arousal, respectively (**Figure 1B, Supplemental Figure 1**). This preparation yields a continuous readout of depth-resolved ACh dynamics throughout the cortical layers in S1, alongside two dissociable behavioral indices, in behaving mice (**Figure 1B**).

**Figure 1.**
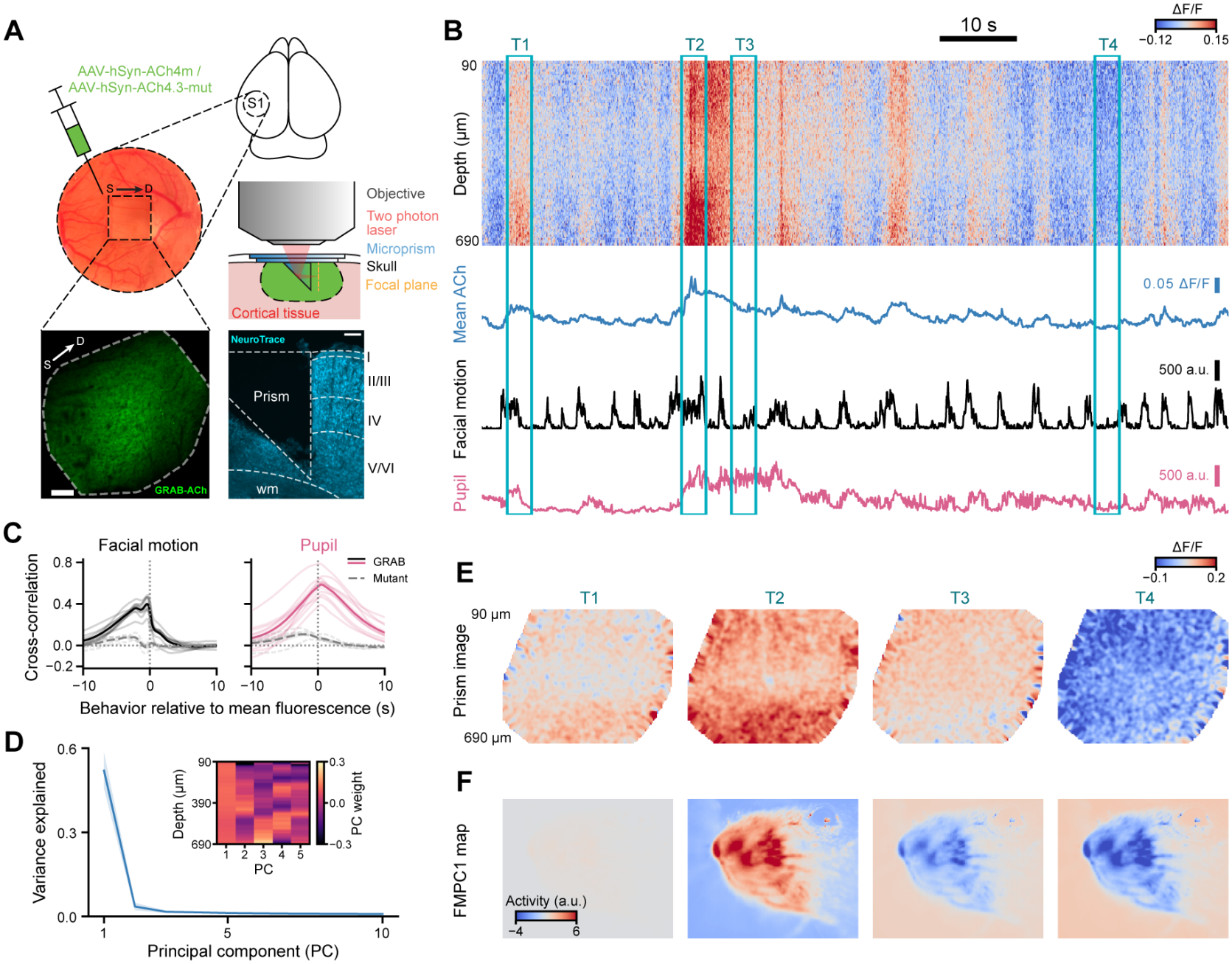
Dynamic laminar ACh patterns are superimposed on a dominant global signal spanning the imaged cortical depth. (A) Illustration of injection paradigm and two-photon imaging through the microprism implantation (top); an example image of GRAB imaging (bottom left; white dashed contour indicates the prism mask ROI; scale bar: 100 μm); an example of NeuroTrace staining with recovered microprism position (bottom right; scale bar: 100 μm). Arrows indicate the orientation of superficial (S) to deep (D) cortical depths. (B) Example data of depth-resolved baseline-corrected ΔF/F fluorescence heatmap, depth-averaged ACh activity, the first facial motion principal component score, and pupil area. Cyan boxes indicate 50-frame time windows T1-T4 selected based on distinct patterns of facial motion and pupil dilation. (C) Cross-correlation between sensor signals and facial motion (left), and pupil area (right). Individual traces show animal-level cross-correlations (n = 9 for GRAB, n = 5 for mutant). (D) Variance in GRAB signals explained by PC1-10 (n = 9 mice). Individual traces indicate individual animals. Inset shows an example animal’s spatial map of fluorescence PC1-5. (E) Temporally averaged prism images of T1-T4 labelled in (B). (F) Temporally averaged facial motion PC1 activity of T1-T4 labeled in (B).

As expected from GRAB and axonal recordings of ACh activity in superficial cortex^17–21,23^, the depth-averaged GRAB-ACh signal was tightly coupled to facial motion and pupil fluctuations, in contrast to the non-functional mutant signal (**Figures 1B,C and Supplemental Figure 2**). To quantify these patterns across depth and time, we performed principal component analysis (PCA) on the depth-resolved ACh fluorescence. In all mice (n = 9), the first principal component (PC) was a spatially distributed signal that spanned the entire depth of observed cortex (**Figure 1D and Supplemental Figures 3A,B**). Within the entire cohort, this first PC explained 0.52 ± 0.06 (mean ± s.e.m.) of the fluorescence variance observed. Thus, ACh signals are widely broadcast across the depth of cortex during spontaneous behavior.

Superimposed on this global signal were dynamic, depth-dependent variations in ACh. To illustrate how the depth profile varied with behavioral context, we examined four epochs with different combinations of facial motion and pupil size **(Figure 1B**). Increasing levels of facial motion and pupil dilation (T1 and T2) correlated with increasing ACh activity, most prominently in deep areas. However, this distribution switched, with deep areas showing relatively lower ACh levels (T3), when the animal stopped facial motion while maintaining pupil dilation. Low facial motion with low pupil dilation (T4) correlated with the lowest ACh across depth (**Figures 1E,F**). These dynamic spatial variations were absent in mutant imaging (**Supplemental Figure 2**). We therefore sought to quantify these spatial differences and determine if they form recurring patterns across animals.

### Recurring spatial features in ACh across three functional laminae

To extract the relative spatial structure of ACh fluorescence changes, we temporally averaged 15 frames (0.97 second) and z-scored them across pixels to generate snapshots. Each snapshot row was averaged to obtain a one-dimensional depth profile that varies over time (**Supplemental Figure 3C**). To assess whether a small set of representative profiles could capture the spatial variation, we first used PCA to reduce the dimensionality of the depth profiles to 5 principal components (PCs), which explain 39.3% of the total variance (**Supplemental Figure 4A**), and performed k-means clustering to group depth profiles according to their spatial similarity. To confirm robustness across method selection, we also clustered full-dimensional data and dimensionality-reduced data by non-negative matrix factorization (NMF) (**Supplemental Figure 4B**). We conducted a K sweep, varying the number of clusters from 2 to 10 to determine the optimal number of distinct clusters in the depth profiles based on silhouette score, compared to the depth-independent temporally shuffled data (**Supplemental Figure 4C**). Although K = 5 showed only subtle optimization in cluster separation, we selected K = 5 after inspection of the resulting profiles, balancing cluster separation and the preservation of distinct spatial patterns (**Supplemental Figures 4C,F**). The C1 motif makes up 40.3% of the data, representing ACh activity broadly distributed across depth. The other motifs each occupy smaller portions of the data but exhibit more defined depth contrast (**Figures 2A,B**).

**Figure 2.**
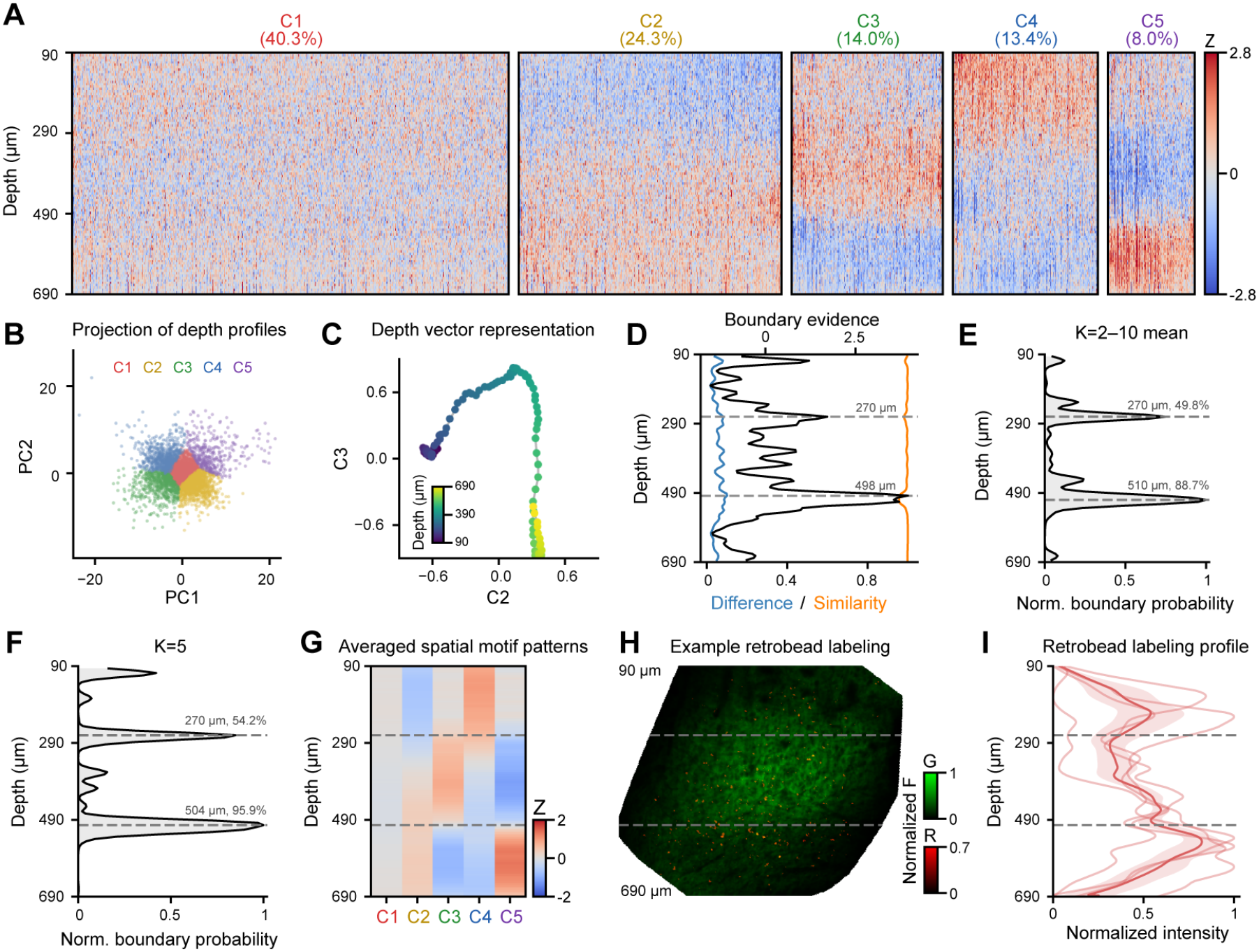
Five recurring spatial motifs are organized across three functional laminae in columnar ACh dynamics. (A) Examples of proportionally subsampled depth profiles (N = 9 mice, n = 5000 depth profiles). (B) Distribution of proportionally subsampled depth profiles in PC1-2 space, colored to indicate clusters. (C) Illustration of representing each depth as a vector of C2-C5, only showing C2-C3 axes for visualization. (D) Boundary evidence (n = 9 mice) computed from angular similarity (orange) and Euclidean distance (blue) between adjacent depth vectors shown in (C). (E) Bootstrapped boundary probability averaged across K sweep of 2-10 for PC-represented depth profiles. Horizontal dashed lines indicate the probability peaks, with annotated boundary depth and stability from bootstrap resamples. (F) Bootstrapped boundary probability at K = 5. (G) Averaged depth profiles for motifs C1-C5. (H) An example image of GRAB expression and retrobead labeling. (I) Normalized retrobead density profile across depth (n = 4 mice). Individual traces indicate density profiles for individual animals. Shading indicates standard error of the mean (s.e.m.).

Because the spatially heterogeneous motifs (C2-C5) appeared to share similar transition depths (**Figure 2A**), we asked whether their spatial patterns reflected a common set of laminar compartments. To identify the boundaries between these compartments, we represented each depth as a four-dimensional vector describing its relative fluorescence across motifs C2-C5 (**Figure 2C**). We then combined angular similarity and Euclidean distance between adjacent depth vectors to quantify boundary evidence (**Figure 2D**), which identified two peaks at 270 and 498 μm. To assess the reproducibility of these boundaries across animals, we bootstrapped all mice and estimated the probability of detecting a boundary at each depth. Boundary locations remained similar when we varied the number of clusters and the representation of data (**Figure 2E and Supplemental Figures 4D,E**). In the five-cluster model, boundaries at 270 and 504 μm divided the ACh motif structure into superficial, middle, and deep functional laminae (**Figures 2F,G**). These functional transition points are within the range expected for anatomical boundaries between L3/L4 and L4/L5 assuming ∼20% tissue compression by the coverslip and prism^27,28^. To further examine whether these functional compartments corresponded to anatomical organization, we drew on previous studies showing that L2/3 and L5A of vibrissal S1 (vS1) send strong projections to L2/3 and L5A of vibrissal M1 (vM1)^29^. We therefore examined a subset of mice (n = 4) injected with retrograde beads in L2/3 and L5A of vM1 that successfully labeled vM1-projecting vS1 neurons. The retrobead labeling profile shows two local peaks at superficial and deep depths, echoing the functional compartments identified from the quantitative modeling (**Figures 2H,I**). Within this organization, each motif can therefore be described by which of the three functional laminae has relatively elevated ACh activity: distributed (C1), middle + deep (C2), superficial + middle (C3), superficial (C4), or deep (C5) (**Figures 2A,G**).

### A transition network of ACh spatial motifs

How does the cortex navigate through these cholinergic motifs? One possibility is that C1, given its centrality in the PC space and symmetry in the distribution of overall ACh activity, acts as a default motif to be passed through during transitions between spatially distinctive states. Alternatively, transitions could be direct. To distinguish between these possibilities, we first identified sustained motif runs of 3 to 20 consecutive snapshots in the same motif (**Figure 3A**). All five motifs exhibited longer run dwell times than expected under the shuffled null model, suggesting significant within-state temporal stability (**Supplemental Figures 5A,B**). Then, for each source motif, we calculated the fraction of departures leading to each destination motif and compared these probabilities with those obtained after shuffling run order (see Methods). C4→C3 and C2→C1 transitions occurred more frequently than expected under the shuffled null, whereas C2→C4, C3→C5, C4→C2, C4→C5 and C5→C3 transitions occurred less frequently (**Figure 3B**). Balancing the numbers of eligible runs across motifs did not change the observed transition organization (**Supplemental Figures 5C,D**). While C1 was the most common destination, it was only significantly favored when coming from C2 (**Figure 3B**). Thus, C1 does not act as a required relay state.

**Figure 3.**
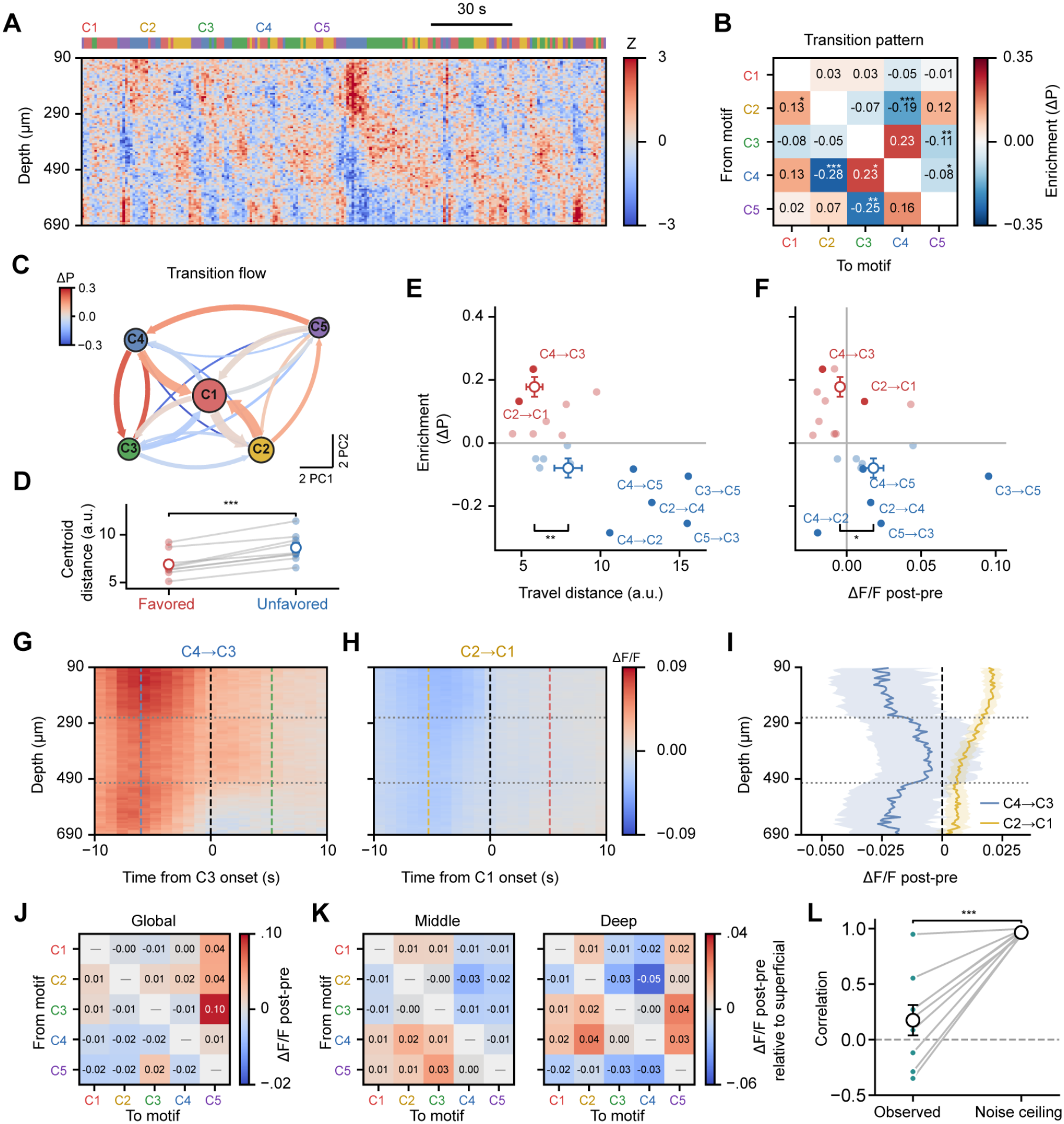
ACh spatial motifs form a transition network and exhibit layer-specific ACh changes. (A) Example data showing the motif transitions and depth profiles. (B) Transition enrichment pattern compared to shuffled probability (ΔP; *p < 0.05, **p < 0.01, ***p < 0.001 for one-sample two-sided Student’s t-test; C2→C1, 0.132 ± 0.046, t(8) = 2.85, p = 0.0214; C2→C4, −0.189 ± 0.024, t(8) = −7.77, p = 5.39×10^-5^; C3→C5, −0.105 ± 0.026, t(8) = −4.00, p = 0.00397; C4→C2, −0.285 ± 0.022, t(8) = −12.77, p = 1.33×10^-6^; C4→C3, 0.234 ± 0.098, t(8) = 2.38, p = 0.0449; C4→C5, −0.083 ± 0.028, t(8) = −2.95, p = 0.0185; C5→C3, −0.255 ± 0.047, t(6) = −5.40, p = 0.00167). (C) Transition flow between C1-C5 represented in PC1-PC2 space. Motif circle size indicates occupancy of eligible runs. Arrow color indicates transition enrichment relative to shuffled probability as in (B). Arrow thickness indicates the raw transition probabilities. (D) Euclidean distance between C1-C5 centroids in the PC1-5 space for favored and unfavored transitions. Individual dots indicate individual animals (favored 6.91 ± 0.43 vs unfavored 8.65 ± 0.48 a.u.; t(8) = −8.68, p = 2.42×10^-5^). (E) Averaged run-level travel distance of all transition pairs in relation to transition enrichment. Individual dots indicate favored (red) and unfavored (blue) transitions. Dark dots with annotated transition directions indicate significant pairs. Open circles indicate the animal-level averaged travel distance and enrichment (favored 5.83 ± 0.52 vs unfavored 7.96 ± 0.87 a.u.; t(8) = −4.08, p = 0.00351). (F) Same as in (E) but for fluorescence changes after transitions compared to before transitions (favored −0.00449 ± 0.00295 vs unfavored 0.01794 ± 0.00673 ΔF/F; t(8) = −2.66, p = 0.0288). (G) and (H) ACh ΔF/F snapshot data aligned to C4→C3 (G) and C2→C1 (H) transition onsets. Black vertical dashed lines indicate the transition onsets. Colored vertical dashed lines indicate the average duration of corresponding motifs. (I) Fluorescence changes after transitions compared to before transitions for C4→C3 and C2→C1. Shading indicates s.e.m. across individual animals. (J) Fluorescence changes across the entire imaged depth after transitions compared to before transitions for all transition pairs. (K) Fluorescence changes in the middle (left) and deep (right) layers relative to the superficial layer after transitions compared to before transitions. (L) Pearson correlation between the fluorescence change matrices of the middle and deep layers in (K) (observed 0.174 ± 0.137 vs noise ceiling 0.965 ± 0.008; t(8) = −6.04, p = 0.000309). Individual dots indicate individual animals.

Rather, motif runs formed a complex network of favored and unfavored transitions (**Figure 3C**). To explore if an organizing principle governed this favoritism between transitions, we examined the spatial separation of motifs and changes in overall ACh activity. Favored transitions connected motifs with significantly smaller centroid distances in PC space than unfavored transitions (**Figure 3D**). However, centroid separation alone could not explain transition directionality. For example, C5→C4 was positively enriched, whereas the reverse transition was unfavored (**Figures 3B,C**). Moreover, individual snapshots occupied broad distributions around their motif centroids (**Figure 2B**), so centroid distances need not reflect the distances traversed during individual transitions. We therefore measured the distance traveled in PC space around transitions (−3 to +3 snapshots) and found that favored transitions traveled shorter distances on average than unfavored transitions (**Figure 3E**).

We note that a random walk would also favor transitions between nearby states over distant ones, which raises the possibility that the proximity-dependent organization could arise from diffusion-like movement in the PC space. To test this, we constructed an anisotropic diffusion model with Gaussian steps parameterized from the observed step distribution (see Methods). Because noise should produce brief crossings when near motif boundaries, we also analyzed short runs of one to two snapshots, which were excluded from the prior analysis. These short runs preferentially transitioned into C1, consistent with brief excursions that return to a central motif (**Supplemental Figure 6A**). The diffusion model matched short runs better than sustained runs, in spatial distribution (**Supplemental Figures 6B,C**), transition probabilities, and enrichment patterns (**Supplemental Figures 6D-F**). However, the model failed to fully account for transition probabilities in either short or sustained runs. Observed PC distributions for each motif were more confined than the model for short runs and more dispersed for sustained runs (**Supplemental Figure 6B**). Differences in transition probabilities and enrichment between observed and modeled data exceeded within-model variability for both short and sustained runs (**Supplemental Figures 6E,F**). Thus, diffusion approximates short-run dynamics, but cannot fully account for the organization of motif transitions at any timescale. Because transitions between more sustained motif states are the least well explained by diffusion, they may reflect behavioral forcing of cholinergic dynamics.

Each motif also spanned a broad spectrum of overall ACh activity (**Supplemental Figure 7A**), raising the question of whether transition preferences were associated with changes in signal amplitude. Favored transition sets were accompanied by changes in ACh of significantly smaller magnitude than unfavored transition sets, and a tendency for decreasing fluorescence, while unfavored transition sets exhibited increasing fluorescence (**Figure 3F**, favored 0.0049 ± 0.0010 vs unfavored 0.016 ± 0.0042 |ΔF/F|, Student’s t-test, t(8) = −2.54, p = 0.035). Because spatial motifs only describe how *relative* ACh levels vary across depth at a specific timepoint, the direction of layer-specific ACh changes during state transitions remains unspecified. For example, the C4→C3 transition pair is accompanied by a decrease in superficial and deep fluorescence, while the C2→C1 transition is accompanied by an increase in superficial and middle fluorescence (**Figures 3G-I**). We characterized these laminar changes across all transition pairs. Most pairs were associated with an overall change in fluorescent signal (**Figure 3J and Supplemental Figure 7B**), but these were differently distributed across layers **(Figure 3K**). Moreover, these laminar differences varied significantly across transitions (**Figure 3L**). Thus, transitions between cholinergic motifs were accompanied by distinct combinations of global and laminar fluorescence changes. Together, these results indicate that the diverse cortical cholinergic landscape is traversed by direct, laminar-selective transitions between states with a preference for those sharing similar spatial structure and global activity level.

### Laminar representation of facial motion and pupil fluctuations

To determine the extent to which behavior drives cortical cholinergic state transitions, we examined whether motif transitions mapped to distinct behavioral contexts. We aligned facial motion and pupil fluctuation around transitions into each motif (C1-C5; **Figure 4A**). Transitions into C1 showed minimal systematic changes in behavior (**Figure 4A**). In contrast, transitions to C2-C5 each provided unique, dynamic patterns of changing pupil dilation and facial motion across the transition (**Figure 4A**). These signatures extended into specific transition pairs (**Supplemental Figure 8**), including the two significantly favored example pairs above (C4→C3 and C2→C1).

**Figure 4.**
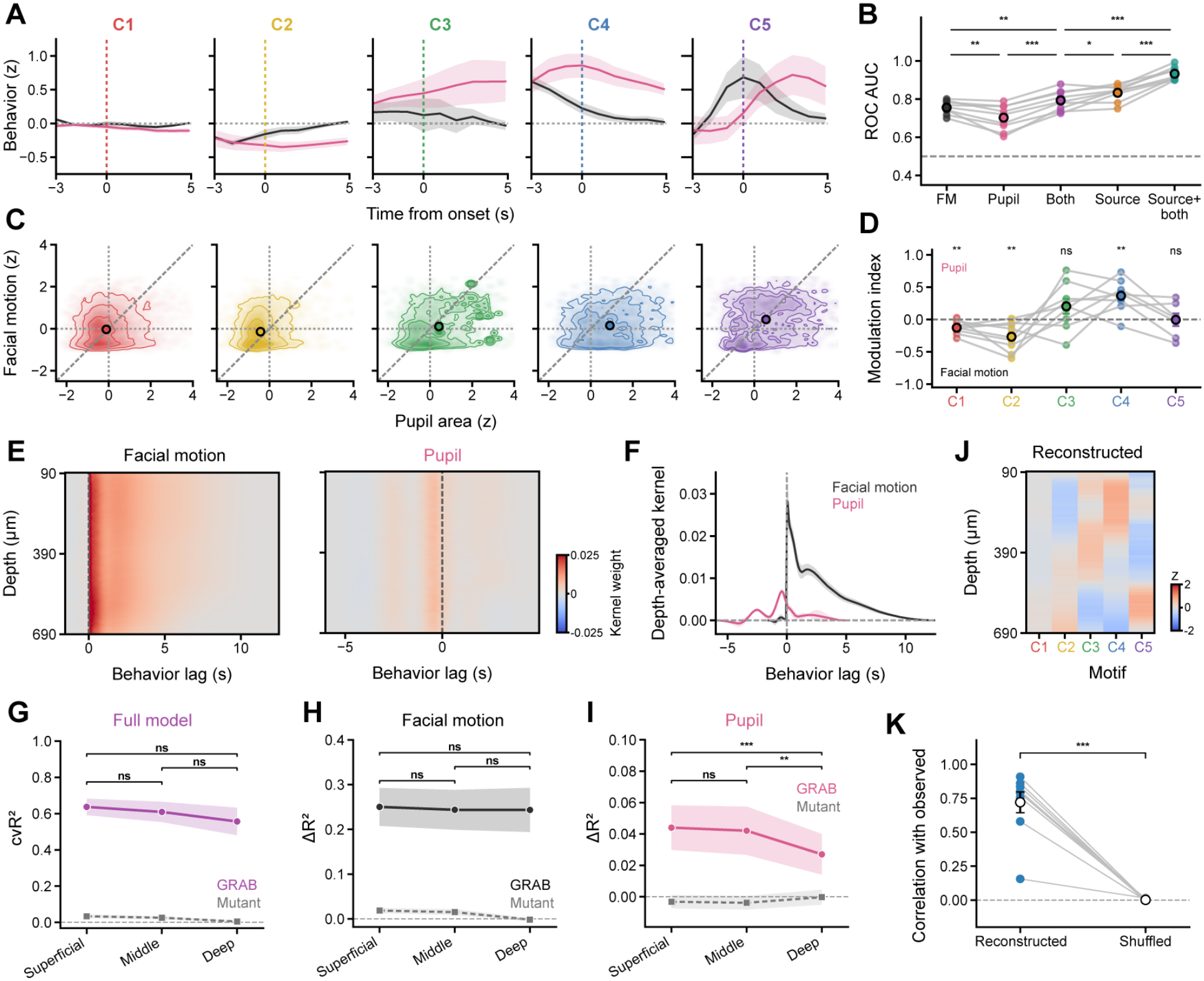
Behavioral signatures of ACh spatial motifs reveal distinct laminar profiles of facial motion and pupil fluctuations. (A) Average z-scored facial motion and pupil area aligned to sustained C1-C5 run onsets. (B) Area under the receiver operating characteristic curve (ROC AUC) for categorical prediction using different models (FM: facial motion; Both: combined behavior; FM vs pupil, t(8) = 3.814, p = 0.00513; pupil vs combined behavior, t(8) = −10.116, p = 7.79×10^-6^; combined behavior vs source, t(8) = −2.915, p = 0.0194; source vs source + combined behavior, t(8) = −9.136, p = 1.66×10^-5^; FM vs combined behavior, t(8) = −4.643, p = 0.00166; combined behavior vs source + behavior, t(8) = −13.528, p = 8.56×10^-7^). (C) Normalized occupancy of motifs C1-C5 projected to the space defined by z-scored facial motion-pupil area. Solid colored circles indicate the animal-level averages of z-scored facial motion and pupil area of each motif. The inner, middle, and outer contours enclose approximately 50%, 80%, and 95% of each motif’s occupancy probability, respectively. (D) Behavioral modulation index of sustained motif C1-C5 runs (C1, t(8) = −3.932, p = 0.00434; C2, t(8) = −3.651, p = 0.00649; C3, t(8) = 1.759, p = 0.117; C4, t(8) = 4.644, p = 0.00166; C5, t(6) = −0.036, p = 0.972). Individual traces indicate individual animals. (E) Spatiotemporal kernels of facial motion (left) and pupil (right) used in the cross-validated behavioral encoding model. (F) Depth-averaged temporal kernels of facial motion and pupil in (E). Shading indicates s.e.m. across individual animals. (G) Variance explained by the full model in three functional laminae (superficial, 0.637 ± 0.046; middle, 0.609 ± 0.056; deep: 0.557 ± 0.076; superficial vs middle, t(8) = 2.111, p = 0.0677; middle vs deep, t(8) = 1.530, p = 0.164; superficial vs deep, t(8) = 2.070, p = 0.0722). (H) Unique variance explained by facial motion in three functional laminae (superficial, 0.250 ± 0.042; middle, 0.244 ± 0.045; deep, 0.243 ± 0.049; superficial vs middle, t(8) = 0.831, p = 0.430; middle vs deep, t(8) = 0.024, p = 0.982; superficial vs deep, t(8) = 0.484, p = 0.641). (I) Unique variance explained by pupil fluctuation in three functional laminae (superficial, 0.0440 ± 0.0142; middle, 0.0421 ± 0.0154; deep, 0.0270 ± 0.0129; superficial vs middle, t(8) = 0.755, p = 0.472; middle vs deep, t(8) = 4.090, p = 0.00348; superficial vs deep, t(8) = 5.093, p = 0.000938). (J) Spatial motifs C1-C5 reconstructed from spatiotemporal kernels in (E). (K) Correlation between observed and behaviorally reconstructed C1-C5 motif profiles compared to null distribution obtained by shuffling motif labels (observed 0.721 ± 0.077 vs shuffled 0.0014 ± 0.0025, t(8) = 9.162, p = 1.62×10^-5^). Individual circles indicate individual animals.

If motif transitions reflect behavioral forcing rather than the intrinsic structure of the transition network alone, behavior that precedes a transition should predict its destination beyond that of the source motif alone. We first tested if pre-transition behavior had any predictive power. Both pre-transition facial motion and pupil dilation provided complementary information that identified the destination state well beyond chance (**Figure 4B**). A model using only the source motif outperformed these behavior-only models, but combining all three predictors yielded exceptionally high predictive performance (**Figure 4B**). From this, we infer that behavior exerts a powerful influence on cholinergic state transitions within constraints imposed by the network landscape.

While behavioral changes can trigger transitions into new motifs, does ongoing behavior sustain the motif once established? To address this question, we examined the distribution of behavioral variables from every snapshot of sustained motif runs (3 to 20 snapshots). Each motif had a distinct profile of pupil and facial activity (**Figure 4C**), so behavioral state differs between motifs beyond moments of transition. Across all motifs, there was substantial variation in behavior from timepoint to timepoint, with the midpoint of these behavioral pairs marking a distinct coordinate for each motif: C1 centralized near the overall mean, and C2-C5 displaced in different directions (**Figure 4C**). Overall, C1 and C2 had significantly stronger average facial motion than pupil dilation, and C3 (non-significantly) and C4 had less during persistent behavioral states (**Figure 4D**). This suggests that the balance of these two behavioral components shapes the spatial distribution of cholinergic signaling across cortical layers.

To address this possibility directly, we independently predicted the set of ACh ΔF/F time series for each depth element (100 rows each spanning 6 µm) as well as the average fluorescence of each functional layer from behavioral spatiotemporal kernels (**Figure 4E**) using cross-validated ridge regression. Facial motion predicted current and, with a long tail, future acetylcholine dynamics. In contrast, pupil fluctuations primarily predicted recent prior ACh dynamics (**Figures 4E,F**). While predictive power appeared structured across depth (**Supplemental Figure 9A**), there were no significant differences in predictability of ACh dynamics between functional layers using a model combining facial motion and pupil fluctuations (**Figure 4G**). To determine if a combined model masked lamina-specific differences in individual predictor utility, we quantified their unique predictor contributions across depth by measuring the reduction in explained variance (ΔR^2^) after leaving the predictor out. Facial motion’s unique model contribution was similar across the three functional laminae, whereas pupil explained significantly more variance in superficial and middle than deep layers (**Figures 4H,I and Supplemental Figure 9B,C**). These distinct spatiotemporal profiles support a model where facial motion sets the global tone of cholinergic dynamics across depth, while pupil reflects shallower cortical cholinergic dynamics.

A differential influence of motor action and arousal across depth combined with behaviorally linked spatial motifs suggests that surface-measured cholinergic signals may not always reflect deeper cholinergic dynamics. To assess this, we predicted ACh from one layer with that of another layer. Superficial and middle layer ACh activity were significantly better predicted by deep layers than vice versa (**Supplemental Figure 10A**). To test whether this is a result of differences in noise level across laminae, we applied low-pass filters with cutoffs from 7.5 to 3 Hz before interlaminar fluorescence modeling, and the patterns remained consistent (**Supplemental Figure 10B**). Thus, the differences in cross-layer predictability suggest spontaneous ACh activity in the deep lamina combines more diverse information than superficial and middle laminae.

To confirm the influence of behavior on cholinergic structure, we predicted spatial cholinergic patterns across depth for every timepoint across all sessions and mice (n = 9 mice, 3 sessions each) from behavior alone. Grouping these timepoints by the original motif labels (**Figure 2A**) reconstructed C1-C5 motifs that matched the spatial structure of the observed dynamics (**Figures 4J,K**). Thus, behavior structures cortical cholinergic dynamics across depth.

## Discussion

The structure of cholinergic signaling patterns across the surface of cortex has recently become clearer with GRAB-based imaging^19,21,23,30^. Here, we rotated these methods to an orthogonal axis and revealed the functional organization of cholinergic signaling across cortical depth. We found spatially structured cholinergic signals ride on top of a shared global broadcast (**Figure 1**). These signals were parsed into five recurring spatial motifs associated with distinct behavioral patterns (**Figures 2-4**). While these motifs were shared with some variations across mice, we do not assert that there are necessarily five and only five spatial patterns across depth. The patterns were clustered from a rather smooth distribution in PC space (**Figure 2B**) that likely reflects a sampling from a continuum of possible patterns from a subset of possible behaviors.

Remarkably, regardless of how many patterns activity was clustered into (K = 2-10), two activity transition points recurred around stable depths of 270 and 498-510 µm (**Figures 2E,F and Supplemental Figures 4D-F**), segregating activity into three functional laminae. These boundaries align well with expected transitions between supragranular, granular, and infragranular layers of S1, after accounting for an estimated 20% tissue compression following microprism implantation^27,28^. Retrobead labeling in a subset of mice was in agreement with this interpretation. This suggests that the cholinergic system can tune neuromodulation with layer-specific resolution in S1. However, without an independent structural marker (*e.g.* fluorescent proteins expressed by layer-specific promoters^31^), the precise correspondence between cholinergic signals and cytoarchitectural boundaries remains unresolved.

Because GRAB-ACh measures the extracellular concentration of ACh, laminar differences in cholinergic innervation and extracellular ACh processing could jointly contribute to this laminar organization. Anatomical tracing has identified cholinergic neurons whose cortical arborizations preferentially occupy superficial or deep laminae, with superficial-projecting populations enriched rostrally and deep-projecting populations concentrated in caudal basal forebrain territories^16^. Cholinergic fibers (ChAT/VAChT) and acetylcholinesterase (AChE) show similar expression patterns in mouse S1^32,33^, with distinct expression in L4 compared to neighboring layers^32–36^, potentially enhancing the contrast in ACh dynamics between supragranular, granular, and infragranular layers. Layer-dependent temporal filtering could therefore contribute to differing spatial profiles even when cholinergic populations receive coordinated drive. But histochemical patterns do not establish release and clearance rates during behavior. Basal forebrain stimulation via electrical, chemogenetic or optogenetic methods may not recapitulate lamina-specific dynamics evoked by natural behaviors. Our measurements therefore leave open the relative contributions of differential release and local extracellular processing.

Cortical cholinergic interneurons in L2/3 are a potential additional local source of extracellular ACh that we did not distinguish from BFCN input. However, the impact of these local neurons on our observed ACh dynamics is likely small. First, they are a subset of VIP+ GABAergic interneurons that constitute <1% of cortical neurons^37^. Second, only a fraction of these genetically identified (VIP+/ChAT+) neurons express functional ACh release machinery^38^. Finally, those that do release ACh in M1 and V1 act sparsely on L1 neurons and neighboring interneurons through nicotinic receptors, mostly sparing deeper layers^38^. Because our imaging began in superficial L2 and extended through L5, the signals reported here are most likely dominated by basal forebrain release, although an interneuron contribution to the superficial-biased motif cannot be excluded.

Our findings show that the laminar distribution of ACh follows a structured temporal organization. Spatial motif transitions with endpoints that were more similar in spatial configuration and overall fluorescence were preferred over dissimilar endpoints. Such transitions could allow the relative influence of ACh across cortical compartments to change without requiring a large column-wide fluctuation. Importantly, these transitions could not be explained by a noise-like diffusion between motifs, indicating that proximity in PC space was not the sole explanation for the observed transition map. Rather, additional factors such as behavior, internal state, motif history, or model parameter mismatch must account for the structure beyond the diffusion model. Our interpretation that changes in behavior drive motif transitions is strengthened by the motif destination prediction analysis, where adding behavior to the source-only model dramatically improved performance.

Facial motion and pupil-indexed arousal coupled to cortical ACh with distinct laminar profiles, suggesting that they may represent partially separable inputs. Although cortical cholinergic signals track movement and pupil-indexed arousal^17,18,20,21,23^ that covary with behavioral state^19^, whether these relationships vary across cortical depth has not been measured. In our recordings, a large fraction of the explained variance was shared between the two predictors, regardless of depth. The variance uniquely explained by facial motion also did not vary across layers, while pupil dilation’s unique contribution was significantly lower in deep layers. A simple interpretation is that movement-related signals are broadcast across cortical depth, while arousal-linked signals are biased towards shallower layers. A potential anatomical explanation for this resides in the basal forebrain. Distinct populations of BF neurons target superficial vs. deep layers of S1^16^, and pupil-coupling varies across BF subregions^24^. If pupil-linked arousal specifically recruits superficial-projecting populations, while movement recruits more broadly, behavioral engagement should result in laminar patterns of ACh similar to what we observed. Differences in upstream input could support selective recruitment of these two projections, while shared input could explain the large overlap in explained variance^15^. However, layer-targeting populations are intermingled within BF nuclei^16,39^, and our recordings do not identify the specific neurons innervating functional laminae. Thus, testing this hypothesis will require recording or perturbing cholinergic populations defined by their laminar projections while measuring depth-resolved cortical ACh signals.

Facial motion and pupil fluctuations explained more than half of the variance in layer-resolved ACh fluorescence, and the predicted signals recovered much of the depth structure of the observed motifs, leaving open what the remaining variance reflects. One possible explanation is that our behavioral tracking is underconstrained. While facial motion is often used as a proxy for movement and drives robust changes in neural network activity^19,25^, locomotion is also associated with strong acetylcholine-induced neuronal modulation^40^. Recent studies show that locomotion alone in ridge regression explains a minimal amount of variance in superficial ACh activity^19,20^, yet unmeasured locomotion or other body movements could still be encoded in deep ACh activity because of the stronger inputs to caudal BFCNs from the caudate putamen^15^. Another possibility is that ACh reflects internal state fluctuations. BFCNs receive inputs from brain regions that are involved in regulating emotional valence and motivation, sensory processing and association^15^. To dissociate the contribution of these non-motor variables from movement, presenting stimuli with strong emotional or sensory values such as odors, air puffs, and social interactions would be especially useful. Some unexplained variance could also arise if the relationship between behavior and ACh is nonlinear or varies with ongoing ACh state. Finally, measurement noise in both fluorescence and behavioral tracking limits predictive performance, so the unexplained variance cannot be attributed entirely to unmeasured biological signals.

The spatiotemporal dynamics of ACh across cortical regions and subcortical structures have manifold impacts on neural information processing^7,19,41–43^. Extending this to the laminar patterns observed here suggests additional ways ACh could shape information processing within single cortical columns or even single neurons. For example, L5 pyramidal neurons serve as a primary output of S1, combining diverse inputs^44^ by distinct computations within distal or proximal compartments^45^ and dendritic branches. Laminarly patterned cholinergic input could dynamically reweight input sources used within these computations and modulate cross-compartment integration^46,47^ to influence cortical output. Our finding that facial motion predicts ACh across all three laminae, whereas pupil area contributes more strongly in superficial and middle compartments, raises the possibility that different portions of the same neuron encounter ACh fluctuations with different behavioral associations. Changes in the laminar distribution of ACh could therefore alter the relative contribution of spatially segregated inputs and their coupling to neuronal output. This provides a potential mechanism through which the observed cholinergic patterns could shape the integration of information across layers within a single cortical neuron.

## Acknowledgements

We thank Yulong Li for providing GRAB-ACh4m and GRAB-ACh4.3-mutant. Financial support was provided to S.A.H. by NIH grant NS120824. C.W. was supported by the USC Graduate School Second Century Russell Fellowship in the course of manuscript preparation.

## Author contributions

C.W. and S.A.H. conceived the study and designed the experiments. C.W. performed the experiments and curated the data. C.W. and A.H. analyzed the data. C.W. and S.A.H. wrote and edited the manuscript and figures.

## Materials

Mice (C57BL/6J, #000664, The Jackson Laboratory)

Rimadyl (Bio-Serv, product# MD 150-2, 2 mg/tablet, 5 gram tablet, Lot# 298436.00) Buprenorphine extended-release (Ethiqa XR, 1.3 mg/mL, Lot# B240043)

Zetamine (VetOne, 100 mg/mL, lot#20040951) Xylazine (Rompun, 100 mg/mL, lot#20050944)

Zetamine/xylazine mix (10 mg/mL and 1 mg/mL, diluted in 0.9% sterile sodium chloride) Phosphate buffered saline (Gibco, lot#3138542)

Triton X-100 (sigma, lot#SLBR3411V) Paraformaldehyde (Alfa Aesar, lot#10232588)

VECTASHIELD Vibrance Antifade Mounting Medium (Vector Laboratories, Inc., lot#ZH0601)

Tissue Plus O.C.T compound (Fisher Healthcare 4585) Germinator 500 (Cellpoint Scientific, product# 5-1450) Halogen cold light source (Amscope, HL150-AY) Isoflurane (VetOne, Fluriso)

Isoflurane machine (VetEquip, S/N AB20548) Stereotaxis (Kopf)

Micro-manipulator (Acu-Rite, DRO103 3X) Dexamethasone (VetOne, 2 mg/mL, LOT#240659) 0.5% bupivacaine (5 mg/mL, Hospira) Bupivacaine mix (0.5 mg/mL)

Meloxicam (VetOne, OstiLox, 5mg/mL)

Hydrogen peroxide topical solution (amazon basics) Betadine solution (avrio health L.P. 10% povidone-iodine) Magic razorless cream shave 3M Vetbond

Parkell C&B Metabond adhesive cement system (Rev: C2023-01-21) Contemporary Ortho-Jet Powder

Ortho-jet liquid Optixcare Eye lube plus

Superglue GH1200

Presto NSK ABF 10050 (Dremel)

Norland optical adhesive 61 (P/N 6101, LOT 612) Genie Teledyne DALSA (CR-GM00-M1280)

Infrared light filter (Edmund optics, 850nm/50nm, 84-802) LUXdrive LED 3023-d-e-1000p (LEDdynamics) Aquasonic clear (Parker, TB-060-0237L)

Olympus XLUMPlanFL N 20x/1.00 W inf/0/FN22 2p imaging: MATLAB R2015b

Behaviors: MATLAB R2007b Nanoject III (3-000-207)

RWD thermostat (69026, homeothermic blanket) 0.9% sterile sodium chloride (Teknova, S5815) NeuroTrace 435/455 (Invitrogen, N-21479)

FST Dissecting Knives (10055-12)

Microprism (Tower optical corporation, 4531-0022, MPCH-1.0)

Coverslips (Warner Instruments, CS-3R, cat# 64-0720, CS-3.5R, cat# 64-0739) Solenoid valve (The Lee Company, LHDA1233215H)

Pressure regulator (Festo, LR-D-MICRO, 526261) Pressure gauge (Festo, MA-27-10-M5)

Plastic tubing (Festo, PAN-6X1)

## Methods

### Animals

This study collected data from 14 C57BL/6J mice (#000664, The Jackson Laboratory); both male (n = 7) and female (n = 7) between 5 and 7 months of age were used during recordings; nine mice (five male and four female) were injected with AAV9-hSyn-GRAB-ACh4m, and five mice (two male and three female) were injected with rAAV9-hSyn-GRAB-ACh4.3-mut. Mice were maintained on a 12:12 reversed light-dark cycle. All procedures were performed in accordance with the University of Southern California Institutional Animal Care and Use Committee Protocol 20732.

### Surgical preparations

Mice were given a 0.5 mg dose of Rimadyl tablet (Bio-Serv) via oral route or 5 mg/mL meloxicam (VetOne) via subcutaneous injection at 10-20 mg/kg 24 hours before, and 2 consecutive days after surgery. Mice were anesthetized in an induction chamber with 3% isoflurane (VetOne, Fluriso). During the entire surgery, the isoflurane was kept at 1-1.5% and a closed-loop heating system was used to monitor the body temperature of mice and to maintain the temperature at 36.7-37.2°C (RWD). For postoperative analgesia, 1.3 mg/mL buprenorphine-XR (Ethiqa XR) was injected subcutaneously on the back based on each animals’ weight (3.25 mg/kg). Optixcare eye lube was applied to mouse eyes to keep them moisturized during surgeries.

Headbar surgeries were performed on 10-week-old mice to minimize subsequent skull growth. Bupivacaine (Hospira) was administered subcutaneously over the skull at 1 mg/kg after chemically shaving the fur around the surgery area using shave cream (Magic razorless cream shave). After an incision on the skin, muscles on the neck were detached with a scalpel to make room for the headbar attachment. Skin was glued back to the bottom of the skull to seal the incision using VetBond (3M). A customized metal headbar was held by an adapter and small magnetic cubes, 3 mm posterior to the back ridge of the skull. Metabond (Parkell C&B) was first applied to connect the headbar and skull. After it dried and hardened, a thin, even layer of superglue (GH1200) was applied to coat the headbar and the skull. Then alternating rounds of dental cement (Lang Dental Mfg. Co., Inc) and superglue were applied until the acrylic fully wrapped the headbar and built a strong connection between the headbar and skull.

One to two weeks after the animals fully recovered from the headbar surgeries, a craniotomy with a diameter of 3.5 mm was made over the barrel cortex (centered at 1.5 mm posterior and 3.5 mm lateral to bregma) using a dental drill (NSK). Mice were also intraperitoneally injected with 2 mg/mL dexamethasone at 2 mg/kg before the procedure to reduce inflammation. A glass pipette with a tip of 10-20 µm in diameter was filled with mineral oil and then backfilled with AAV9-hSyn-GRAB-ACh4m or rAAV9-hSyn-GRAB-ACh4.3-mut (BrainVTA Co., Ltd.). The pipette was lowered to 900 µm below pia. 100 nL of GRAB-ACh4m (n = 9) or GRAB-ACh4.3-mut (n = 5) was injected at 1 nL/s (Nanoject III) there, followed by a 3-minute wait time. Then the pipette was elevated to 700 µm, 500 µm, 300 µm, and 100 µm, respectively, each followed by an injection of 100 nL GRAB-ACh4m or GRAB-ACh4.3-mut and a 3-minute wait time.

After the injections were completed, a glass window assembly made by gluing (Norland Optical Adhesive) a 3.5-mm-diameter glass coverslip on top of a 3 mm round glass was placed on top of the craniotomy and glued with VetBond.

A second small craniotomy was made over vibrissal motor cortex (vM1, 1.0 – 1.2 mm anterior, 0.9 mm lateral to bregma). Similar to GRAB injections, a glass pipette with a tip of 30-50 µm was backfilled with diluted (in sterile saline solution at a 1:3 ratio) red retrobead (LumaFluor). The pipette was lowered to 500 µm below pia. A total volume of 250 nL retrobead was injected at 2 nL/s. 5 minutes after the injection was finished, the pipette was withdrawn from the tissue and the craniotomy was sealed with VetBond.

3 weeks after the virus and retrobead injections, two-photon imaging was performed to ensure expression of GRAB sensors. The original window was removed by carefully drilling away the VetBond. A prism assembly made of a two-layer glass window (mentioned above) glued to a 1 mm microprism with aluminum-coated hypotenuse (Tower optical Co.) was placed over the location of the removed window. To allow the microprism to be installed, an incision in the center of the cranial window was made by lowering a diamond knife (FST) 1 mm below the pia. Once the knife was at the target depth, it was moved 1 mm laterally (away from bregma-lambda) to create a pocket for the microprism. The knife was left at the lateral position for 5 minutes to reinforce the pocket. Then the knife was returned to its original position and lifted slowly. The microprism assembly was held by a customized vacuum line and lowered 1 mm below pia into the insertion pocket. Finally, the assembly was glued down with VetBond and the vacuum line was removed^27^.

### Two-Photon Imaging

Imaging was performed at 15.44 frames per second using a two-photon microscope (Neurolabware). The microscope is equipped with a Pockels cell (350-105-02 KD∗P EO modulator, Conoptics), a galvanometer scanner (6215H, Cambridge Technology), a resonant scanner (CRS8, Cambridge Technology), and an objective (XLUMPLFLN20XW, Olympus). We used an 80 MHz 920 nm laser (Insight DS+, Spectra-Physics) to excite GRAB-ACh4m or GRAB-ACh4.3-mut (green channel), and retrobead (red channel). For the green channel, a 510 nm emission filter (FF01-510/84-50, Semrock) and a GaAsP photomultiplier tube (H10770B-40, Hamamatsu) were used to capture fluorescence. For the red channel, we used a 607 nm emission filter (FF01-607/70, Semrock) and a GaAsP photomultiplier tube (H11901-210 MOD, Hamamatsu). To image the prism view, we applied a pea-sized drop of aquasonic clear gel (Parker) on top of the cranial window and lowered the objective until we were able to see a clear square shadow indicating the surface of the prism and the surrounding brain tissue. From there, we continued to lower the objective for about 900-1000 µm until a clear and focused imaging view appeared, which served as the imaging plane. The field of view (FOV) was 512 x 796 pixels (1.50 μm per pixel, corresponding to a 768 μm x 1,194 μm FOV).

### Face Video Recording and Tracking

Before recording sessions, all the mice were habituated to the experimenter and imaging rig. Mice were head-fixed on the imaging rig and imaged for 20-35 minutes without any external stimuli. All mice underwent three spontaneous sessions, separated by intervals ranging from a few days to a few weeks.

Together with two-photon imaging, the face video recording was controlled by MATLAB-based software Scanbox with customized modifications. The face camera (Genie M1280) received triggers from the two-photon microscope and therefore had a sampling rate of 15.44 Hz. To illuminate the mouse face, we installed an infrared light source (LEDdynamics) next to the face camera at the front left side of the mouse. A bandpass filter (Edmund optics, 850nm/50nm, #84-802) was used to block the two-photon excitation light. To allow dynamic fluctuations in pupil size and reliable tracking, we installed a dim red LED light source in front of the mouse to reduce the maximal pupil size. A customized blackout curtain was used in front of the objective to minimize bleed-through of LED light into PMTs.

To track animals’ facial motion, we used Facemap^25,26^ to extract 500 principal components of the motion energy from each video individually and used the first principal component to index facial motion because it consistently captures a global facial activation pattern across recording sessions and animals (**Supplemental Figure 1**). Pupil area was also extracted from each video and preprocessed using Facemap.

### Histology

Following the last recording session, mice were anesthetized with an intraperitoneal injection of zetamine/xylazine mix (80-100 mg/kg and 5-10 mg/kg for zetamine and xylazine) and perfused using PBS, 4% paraformaldehyde, and PBS, 10 minutes each. The brain was then carefully dissected and kept in 8% paraformaldehyde, 15% sucrose, and 30% sucrose, sequentially, 1 day each. The brain was blotted dry and frozen in O.C.T compound, and cryo-sectioned (CM1950, Leica) at 50 µm thickness. After sectioning, the slices were washed and stained with NeuroTrace fluorescent Nissl stains following the product’s protocol with customized modifications. NeuroTrace was diluted in PBS at a 1:200 ratio. After staining, the sections were mounted with an antifade mounting medium (Vector Laboratories, Inc.).

### Two-photon imaging preprocessing

Preprocessing of two-photon imaging data was performed in MATLAB and Python using custom scripts, together with Scanbox utilities. For each imaging session, we generated an expression-field mask defining valid imaging pixels and a user-defined cortical orientation axis in MATLAB. Then in Python, we manually aligned and morphologically refined the MATLAB-defined prism masks for each mouse based on the vascular landmarks in averaged images to generate the common coordinate system. Imaging frames were registered into the animal-specific common coordinate system.

The registered images were downsampled by a factor of four (rendering a resolution of 6 μm per pixel) before being resampled into the final orientation axis-aligned downsampled common coordinate system using bilinear interpolation, with pixel values outside the prism mask assigned NaN. The prism grid was then oriented so that increasing row number represented progression from superficial to deeper depths in the imaged cortex. Pixelwise fluorescence was baseline corrected as:

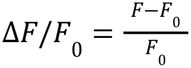

where *F*_0_ was estimated using a second-order, zero-phase Butterworth low-pass filter with a cutoff at 0.001 Hz. Pixels with numerically zero *F*_0_ were assigned NaN. To reduce filtering edge artifacts at both ends of a recording session, each fluorescence trace was reflection-padded by 300 s at both its beginning and end before filtering; the padded samples were removed afterward. Pixels were retained for baseline estimation if they contained values in at least 90% of recording frames. Missing values in retained pixels were linearly interpolated before filtering.

### Snapshot and depth profile construction

Baseline-corrected prism movies were temporally downsampled by averaging non-overlapping 15-frame blocks of preprocessed imaging data to produce “snapshots”. This improved SNR of imaging data while preserving the temporal dynamics in ACh.

Incomplete 15-frame blocks at the end of a recording were discarded. Each two-dimensional snapshot was independently z-scored across all valid pixels over the population standard deviation:

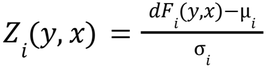

where µ*_i_* and σ*_i_* were the mean and population standard deviation, respectively, of all valid pixels in snapshot *i*. Depth profiles were then constructed by averaging the z-scored pixel values in each row of the pixelwise z-scored snapshots, generating a one-dimensional relative fluorescence distribution as a function of cortical depth across time. The source snapshots contained prism rows beginning at the 5th row and included a total of 120 source rows. To limit edge effects in subsequent analyses, these depth profiles were further cropped to retain the middle 100 rows (15th to 114th rows), representing approximately 600 µm at 6-µm resolution.

For GRAB-ACh4m recordings, a total of 50,472 snapshots from 27 sessions and nine animals were pooled. Missing values at a given depth were reconstructed independently for each snapshot using linear extrapolation from the five immediately preceding valid depth rows. For snapshot i, a least-squares line was fitted across these five rows:

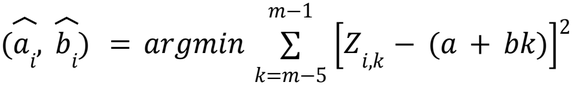

where *m* denotes the first missing row and *Z_i_*_,*k*_ is the within-snapshot z-scored depth value. Each missing row *r* ≥ *m* was then estimated as:

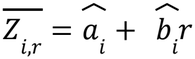

After extrapolation, values were standardized independently at each depth across the pooled snapshot dataset:

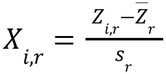

where *i* indexes snapshots and *r* indexes depth rows, *Z* is the z-scored value at a given snapshot *i* in row *r*, *s* is the standard deviation of row *r*. Thus, the clustering feature matrix had dimensions 50,472 snapshots × 100 depth rows.

### Principal component analysis (PCA) and full-dataset motif clustering

The clustering analysis included 50,472 non-overlapping fluorescence depth profiles spanning 100 depth rows from 27 imaging sessions in nine GRAB-ACh4m animals. PCA was fitted to the complete standardized matrix using centered, deterministic full singular-value decomposition. Twenty components were calculated, and PC1-5 were retained for the primary clustering analysis in **Figure 2**. The first five components individually explained 17.04%, 11.04%, 6.20%, 2.78%, and 2.22% of the variance, respectively, accounting for 39.28% cumulative explained variance. The first 10 and 20 components cumulatively explained 46.14% and 56.21% of the variance.

K-means was fitted separately for a K sweep of 2-10 to all 50,472 depth profiles in PC1-PC5 space using Lloyd’s algorithm, 50 initializations per K, and deterministic K-specific random seeds. For each K, K-means minimized the within-cluster sum of squared Euclidean distances. Silhouette coefficients were estimated using 10 independently generated animal-balanced subsets of 5,000 snapshots. For profile *i*, the silhouette score was:

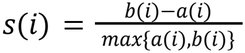

where *a*(*i*) is the mean distance from profile *i* to other profiles in its own cluster, and *b*(*i*) is the minimum mean distance from profile *i* to any other cluster. To maintain reproducible labels across downstream analyses, clusters were relabeled in descending order of full dataset occupancy, such that C1 represented the most prevalent cluster and C5 the least prevalent.

Clustering robustness was additionally evaluated using three representations of the same standardized depth profile matrix: the complete 100-dimensional depth profiles, PC1-PC5 projected representation, and a rank-5 signed-split non-negative matrix factorization (NMF) representation. For signed-split NMF, the positive and negative parts of each profile were concatenated, coordinate-descent NMF was fitted to this non-negative matrix, and signed spatial components were reconstructed as the difference between their positive and negative component weights. Rank 5 accounted for 32.4% of the reconstruction variance. K-means was independently refitted for K = 2–10 in each representation.

For the shuffled control, snapshot order was independently permuted for every depth row within each imaging session. This preserved the session-specific marginal distribution of each depth row while disrupting cross-depth simultaneity. PCA, signed NMF, and K-means were then refitted to the shuffled data using the same settings as the observed-data analysis.

### Laminar boundary analysis

Laminar boundaries were estimated from the cluster profiles using an animal-level bootstrap. For each animal, an animal-specific motif profile was generated by averaging the depth profiles in each cluster. Boundary detection operated directly on the animal-averaged motif profiles. Weak motifs were excluded from boundary estimation using a profile-strength measure combining root-mean-square magnitude and depthwise variability:

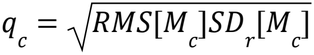

where

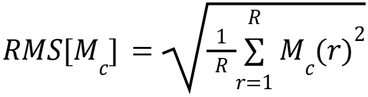

Motifs with *q_c_* < 0. 35*max_c_* (*q_c_*) were excluded unless this would leave fewer than two motifs, in which case all motifs were retained.

At each pair of adjacent depth rows, the retained motif values were represented by vectors *m_r_* and *m_r_*_+1_. Adjacent-depth cosine similarity and Euclidean difference were calculated as:

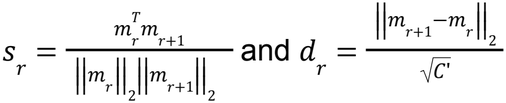

where *C*’ is the number of retained motifs. Each measure was then standardized across all the adjacent-depth positions, and the combined boundary evidence profile was defined as:

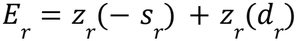

The evidence profile was smoothed with a Gaussian kernel with σ = 1. 25 rows (7.5 μm). The two strongest local peaks separated by at least eight rows, or 48 μm, were selected as candidate boundaries.

Uncertainty was estimated using 5,000 animal-level bootstrap resamples. In each draw, the nine animals were sampled with replacement, animal-level motif profiles were reconstructed, and boundary evidence and peak locations were recalculated. The same bootstrap draws were used for K = 2-10. For a given *K*, boundary probability at row *r* was defined as:

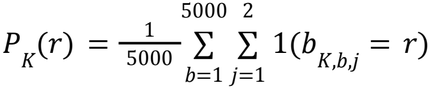

where *b_K_*_,*b*,*j*_ denotes boundary *j* from bootstrap draw *b*. Probability profiles were smoothed with a Gaussian kernel with σ = 1. 5 rows (9 μm). Boundary stability was also estimated as the fraction of bootstrap calls falling within three rows, or 18 μm, of a peak in the aggregated probability profile.

### Retrobead density profiles

Retrobead density analysis was restricted to four GRAB-ACh4m animals that had successful retrobead labeling. Second-channel data were processed from the original SBX recordings in Python. The first 3,000 frames were averaged, registered to the animal-specific common coordinate system, masked using the common prism mask, and resampled along the prism orientation axis at native spatial resolution (1.50 μm per pixel). Valid pixels in the full prism image were normalized to the maximum valid pixel intensity and thresholded at the 99th percentile. At each depth, the profile value was calculated as the mean normalized intensity of pixels at or above this threshold.

Each animal’s profile was smoothed using a cubic smoothing spline with smoothing parameter *p* = 0. 0001. The smoothed profiles were independently min-max normalized within each animal profile.

For the representative two-channel overlay (**Figure 2H**), normalized retrobead channel (red) values below the session-specific 99th-percentile threshold were set to zero. The GRAB reference image (green) was min-max normalized over valid prism pixels and displayed with a gamma exponent of 1.5 for visualization. These display transformations were not used to calculate the quantified retrobead intensity profiles.

### Transition analysis

For all transition and run-level behavioral analyses, consecutive snapshots carrying the same motif label were collapsed into individual motif runs. Runs were defined separately within each session and were never joined across session boundaries.

Sustained runs were defined as runs lasting 3-20 snapshots, corresponding to approximately 2.9-19.4 s at a frame rate of 15.44 Hz. Short runs were defined as runs lasting 1-2 snapshots. For a transition to be eligible, both the source and immediately following destination run had to satisfy this duration criterion. An excluded run broke continuity, and transitions were not bridged across excluded runs.

Transition probabilities were calculated independently for each animal after pooling eligible transitions across that animal’s sessions. For a source motif *i* and destination motif *j*:

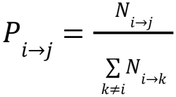

where *N* is the number of transitions from the source motif *i*. Probabilities were treated as missing when an animal had no eligible outgoing transition from the source motif.

A transition null distribution was then generated separately for each animal using 5,000 permutations to disrupt the temporal ordering. Within each session, complete paired blocks containing the motif identity and run duration were permuted. The run duration criterion was reapplied after permutation. This procedure preserved session boundaries, motif occupancy, and each motif-specific run duration. Adjacent equal labels introduced by permutation were ignored, so probabilities remained conditional on an actual motif change. Transition enrichment was defined for each animal as the observed transition probability minus the mean probability under the animal-specific null distribution:

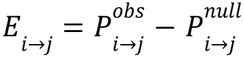

For the depth-resolved fluorescence change around the transitions, fluorescence was expressed as baseline-corrected ΔF/F. At each depth, the average fluorescence of the last three source-run snapshots was subtracted from that of the first three destination-run snapshots:

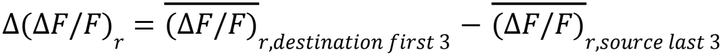

### Behavior-independent diffusive model

To determine whether the motif-transition structure could be explained by continuous stochastic movement through the low-dimensional activity space, a behavior-independent anisotropic Gaussian first-order vector autoregressive model was fitted in the original PC1–PC5 coordinates. PCA scores were centered by each animal’s mean, and the transition matrix was estimated by pooled multivariate least squares over all adjacent within-session snapshot pairs:

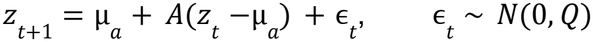

where *z_t_* is the five-dimensional PCA score, µ*_a_* is the mean score of animal *a*, *A* is the fitted 5 × 5 transition matrix, and *Q* is the full covariance matrix of the fitted innovations. Thus, both deterministic relaxation and stochastic diffusion were allowed to be anisotropic and correlated across PCs. Neither motif identity nor behavior was used to fit this model.

5,000 independently simulated distributions retained the observed first PCA position and number of snapshots in every session. Each simulated state was assigned to its nearest fixed observed K = 5 centroid in PC1–PC5 space. The resulting motif occupancy, run-length distribution, transition probabilities, transition enrichment, and PC-space occupancy were compared with the observed data.

Run-specific analyses distinguished short runs of 1–2 snapshots from sustained runs of 3–20 snapshots in the simulated datasets. 1,000 simulated datasets were analyzed, with 20 independent run-block permutations per simulated dataset to define each simulation’s own enrichment baseline. Transition-pattern discrepancy was summarized using the source-balanced total-variation distance for transition probabilities and RMSE for enrichment:

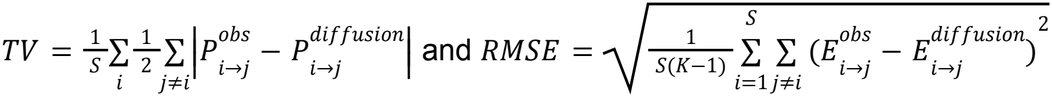

where *S* is the number of source motifs with valid observed and simulated transitions and *K* − 1 is the number of off-diagonal targets per source motif.

#### Motif transition classification and Receiver Operating Characteristic (ROC)

ROC analysis was used to quantify how well behavior and the identity of the current motif distinguished the destination motif. This analysis was performed on sustained motif runs only. Behavior immediately preceding each transition was summarized from the final three snapshots of the source run. The mean and temporal slope of z-scored facial motion and pupil were used as behavioral predictors. The source motif was represented by five one-hot indicator variables. Models were fitted separately for each animal using an L2-regularized multinomial logistic regression. Predictors were standardized before fitting, and the classifier used balanced class weights, an inverse regularization strength of *C* = 1, the L-BFGS optimizer, and a maximum of 2,000 iterations. The probability of entering target motif *k* was modeled as:

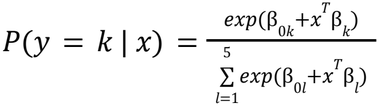

One-versus-rest ROC curves were calculated for every target motif represented in an animal. The animal-level macro-average AUC was the unweighted mean across represented target motifs. Class-specific true-positive rates were interpolated onto a common false-positive-rate axis and averaged to obtain each animal’s macro-average ROC curve.

### Run-level behavioral modulation index

Modulation-index analysis retained only sustained runs (3-20 snapshots), leaving 5,573 duration-eligible runs with finite facial motion and pupil measurements. Within each eligible run, z-scored facial motion and pupil size were averaged. The bounded run-level modulation index was calculated as:

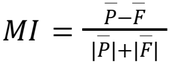

where *P̄* and *F̄* denote the z-scored run-level averaged pupil area and facial motion, respectively. Runs with a zero or numerically negligible denominator were assigned missing values.

### Raised-cosine behavioral encoding model

Layer- and depth-resolved behavior encoding was evaluated independently of motif identity using the continuous frame-by-frame ΔF/F time series at 15.44 Hz. Facial motion PC1 was oriented to correlate positively with total motion, and facial motion PC1 and pupil area were separately z-scored within each session. For the layer-resolved analysis, ΔF/F was averaged over superficial (90–264 µm), middle (270–498 µm), and deep (504–684 µm) rows using boundaries at 270 and 504 µm, and each laminar trace was z-scored within session. The depth-resolved analysis instead used all 100 traces from 90 to 684 µm at 6-µm spacing, with each depth trace z-scored within individual sessions.

Behavioral histories were represented with compact raised-cosine bases. For a one-sided log-time basis, the sampled basis functions were:

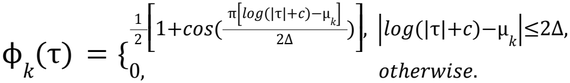

with log-spaced centers µ_k_; sampled columns were normalized to a peak value of one. Positive lag was defined as behavior leading fluorescence, such that a lagged regressor was:

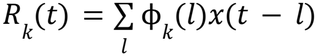

Facial motion was represented by nine log-spaced basis functions spanning 0-12.5 s and two compact linear raised-cosine margin functions centered at −0.5 and −1.0 s with 0.5 second half-width. Pupil area was represented by eight log-spaced functions spanning −6 to 0 s and four additional forward functions spanning 1 frame to 5 s. Lagging was performed independently within each session without circular wrapping; samples requiring data outside a session were excluded. The design also contained an unpenalized intercept. For animal *a*, the multi-output ridge model was:

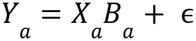

with coefficients estimated as:

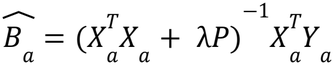

with a ridge penalty λ scaled with a hyperparameter α = 0. 001. One coefficient set was fitted per animal and cross-validated by leaving one session out within each animal.

Model performance was evaluated by cross-validated variance explained:

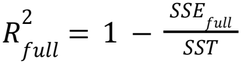

The unique contribution of predictor *q* was estimated by removing all basis columns for that predictor, refitting the reduced model on each training set, and calculating the difference between variance explained by the full and reduced model:

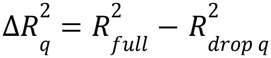

For motif reconstruction, the final animal-specific facial and pupil kernels were convolved with the continuous within-session behavioral time series and summed.

Frame-level predictions were averaged over the original 15-frame snapshot windows. Predicted profiles were then standardized first across depth within each snapshot and subsequently across snapshots at each depth, matching the standardization procedures applied in observed profile construction. Reconstructed and observed depth profiles were averaged for each animal and motif using all valid motif snapshots. Reconstruction accuracy was measured as the Pearson correlation across the five motif-by-depth matrices. The shuffled reference was obtained by evaluating all 119 nonidentity permutations of the five reconstructed motif labels within each animal.

## Supplemental Figures

**Supplemental Figure 1.**
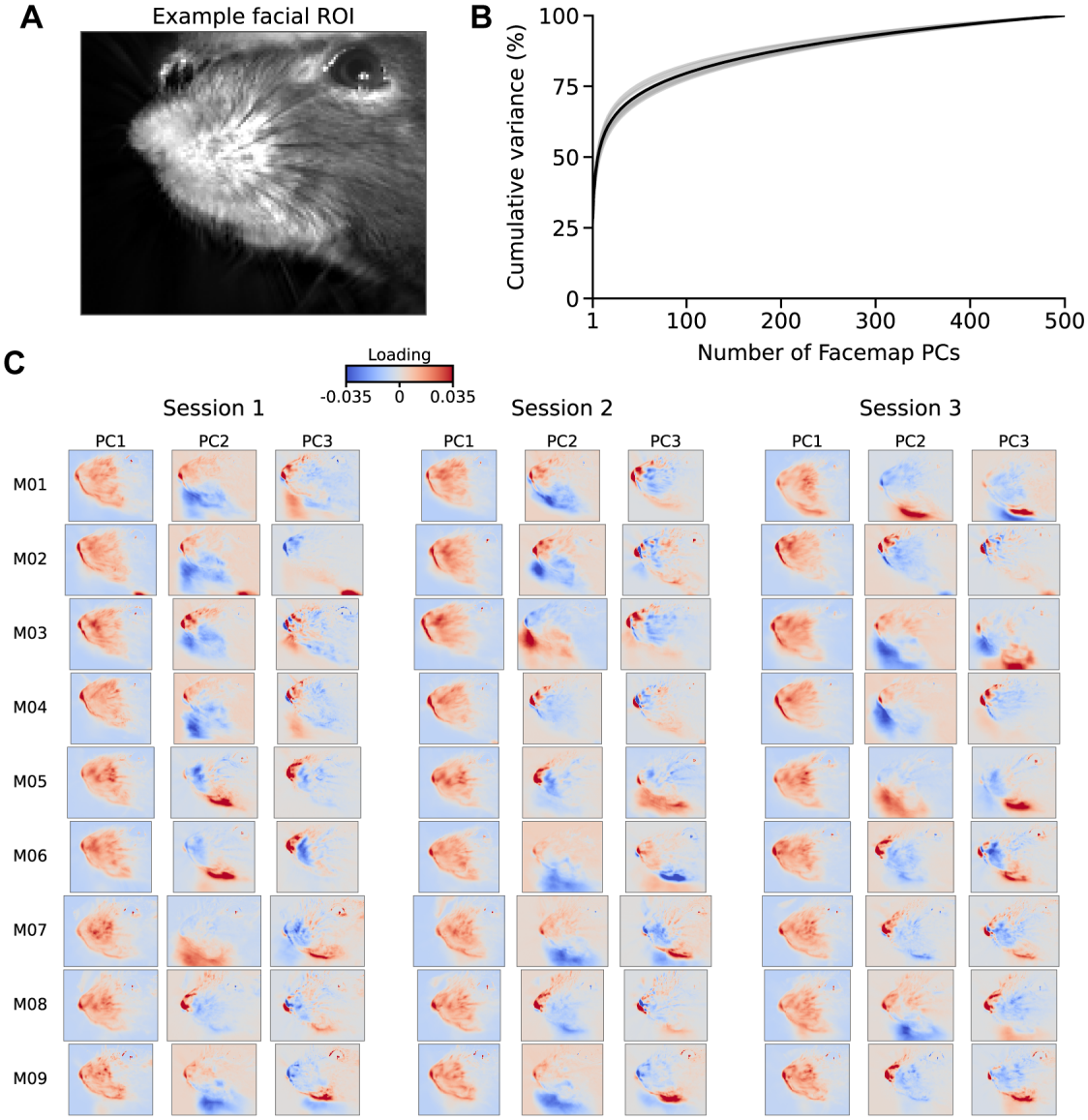
The first facial motion principal component consistently captures a global facial motion component (A) An example face recording ROI used to compute facial motion principal components in Facemap. (B) Cumulative variance explained by Facemap-rendered PC1-500 (n = 9 mice). Variance explained by PC1 across animals: 28.74 ± 0.56% (mean ± s.e.m.). (C) Spatial map of facial motion PC1-3 for individual recording sessions.

**Supplemental Figure 2.**
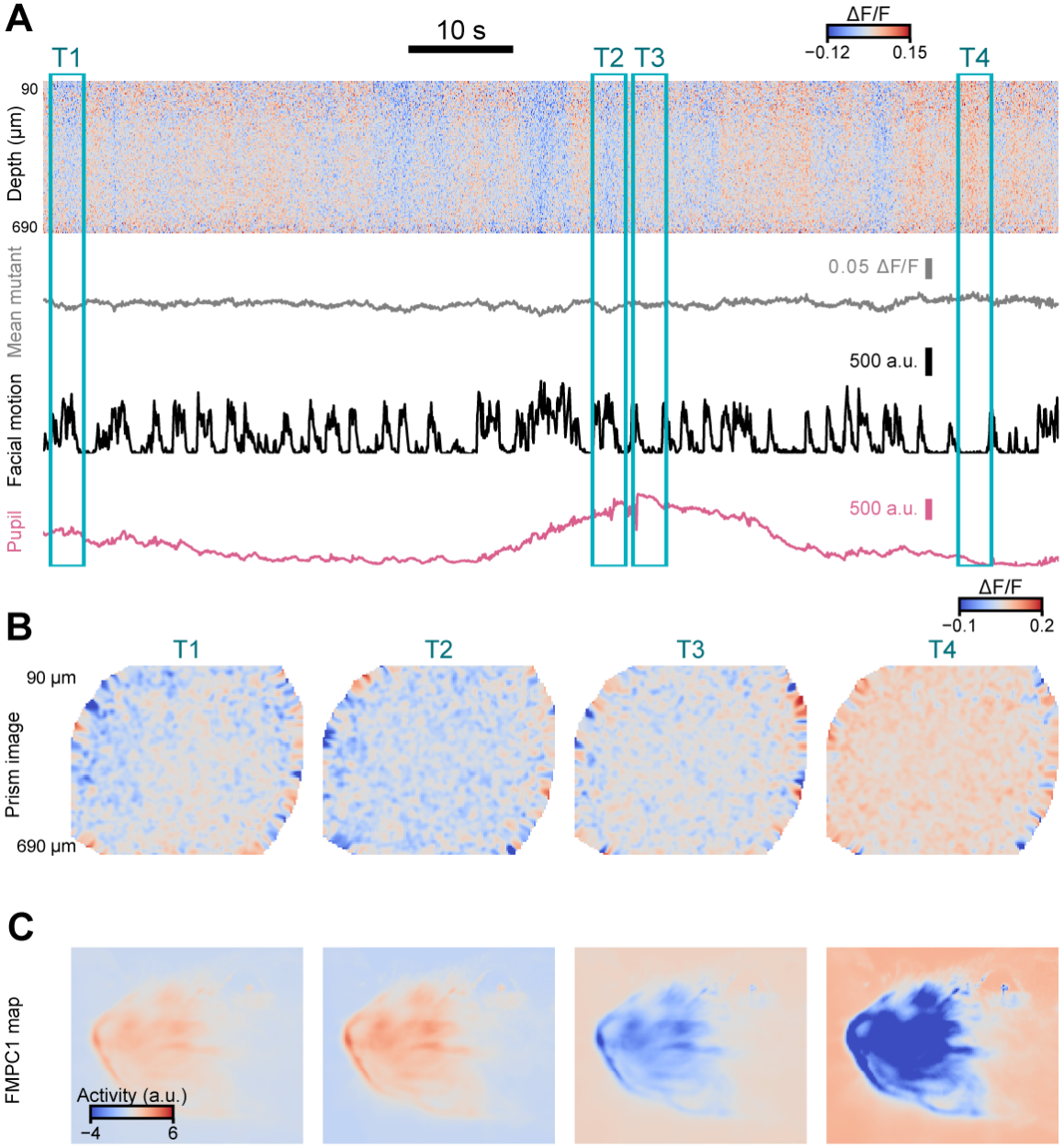
Activity-independent mutant imaging does not exhibit the behaviorally related spatial variations in Ach (A) Example data of depth-resolved baseline-corrected fluorescence heatmap, depth-averaged mutant activity, the first facial motion principal component score, and pupil area. Cyan boxes indicate 50-frame time windows T1-T4 selected based on distinct patterns of facial motion and pupil dilation to match the T1-T4 windows in **Figure 1B**. (B) Temporally averaged prism images of T1-T4 labeled in (A). (C) Temporally averaged facial motion PC1 activity of T1-T4 labeled in (A).

**Supplemental Figure 3.**
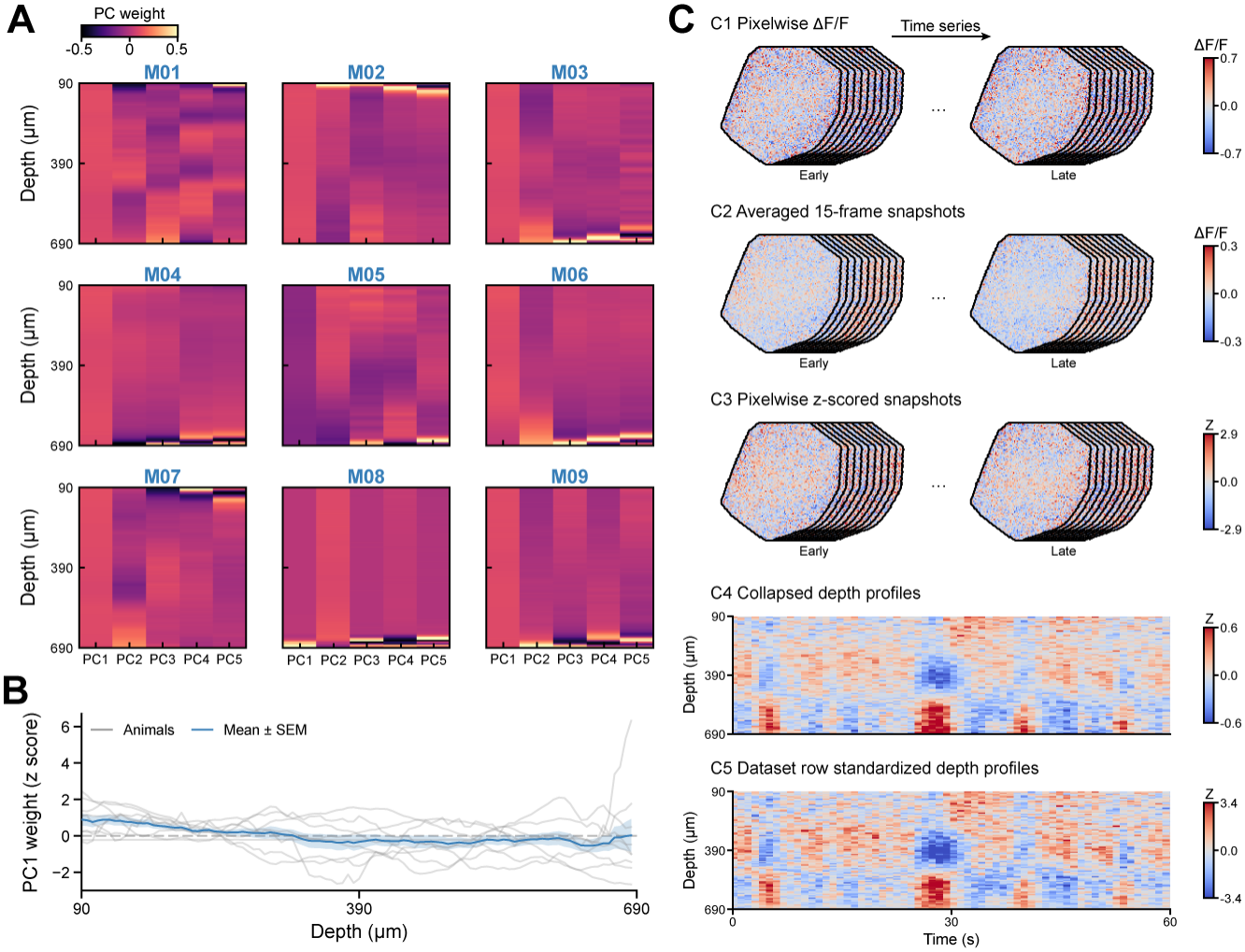
Framewise normalization reveals the relative depth structure in ACh activity (A) Spatial maps of the first five principal components PC1-5 of ACh ΔF/F for individual animals. (B) Depth profiles of PC1 weights for individual animals (gray) and the population mean ± s.e.m. (blue). (C) Illustration of framewise normalization steps to obtain snapshots and depth profiles.

**Supplemental Figure 4.**
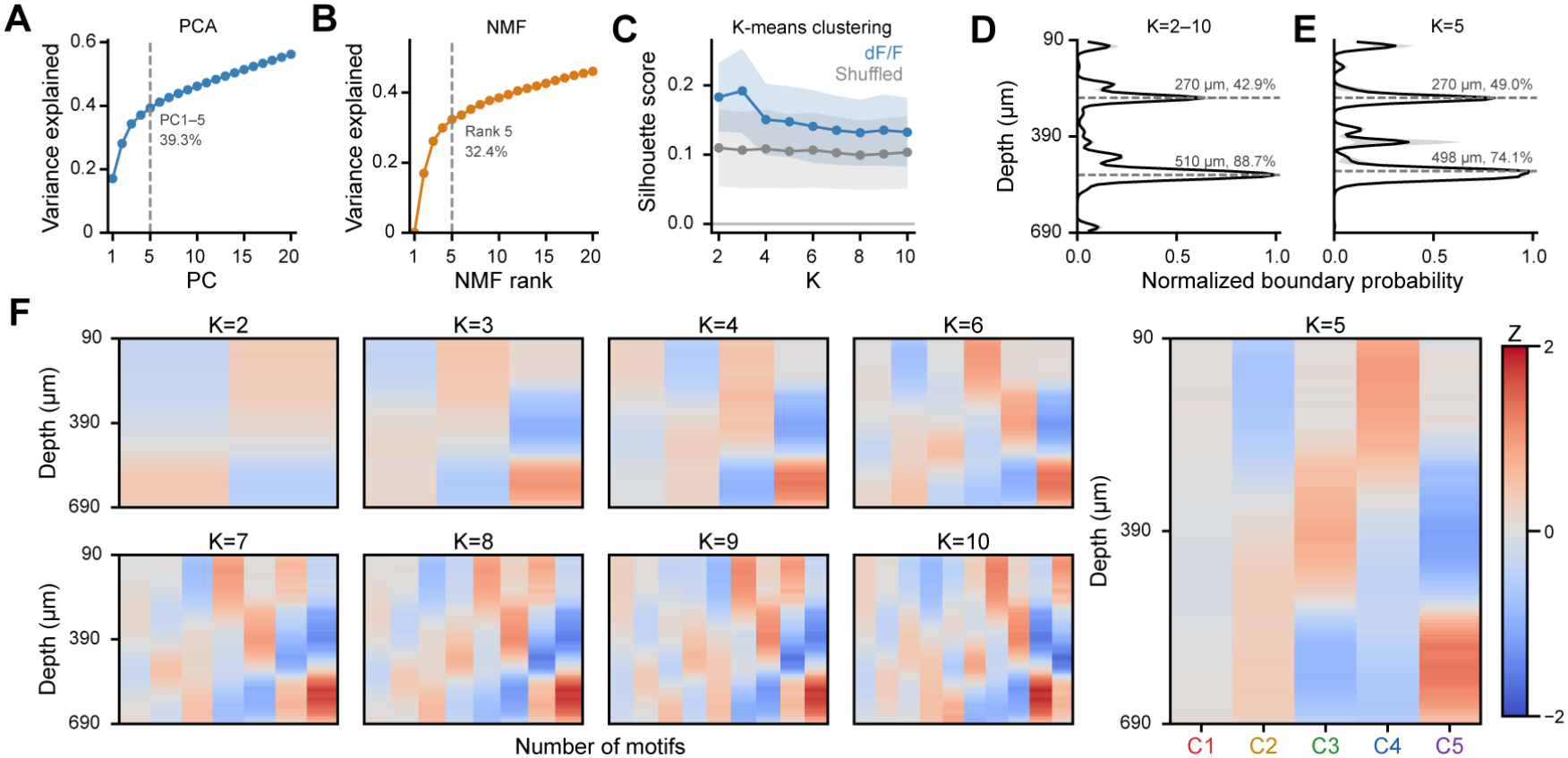
K-means clustering reveals five clusters and produces stable boundaries. (A) Cumulative variance explained by PC1-20 extracted from pooled standardized depth profiles. (B) Cumulative variance explained by NMF rank 1-20 extracted from pooled standardized depth profiles. (C) Silhouette scores across K sweep of 2-10 averaged across full dataset, PCA-reduced dataset (PC1-5), and NMF-reduced dataset (NMF rank 1-5). Shading indicates s.e.m. across three data representations, same in (D) and (E). (D) Bootstrapped boundary probability averaged across K sweep of 2-10 for all three data representations (full dimension, PCA, and NMF). Horizontal dashed lines indicate the probability peaks, with annotated boundary depth and stability from bootstrap resamples (see Methods). (E) Bootstrapped boundary probability at K = 5 averaged across three data representations. (F) Averaged motif profiles across K sweep of 2-10 with PCA-reduced dataset.

**Supplemental Figure 5.**
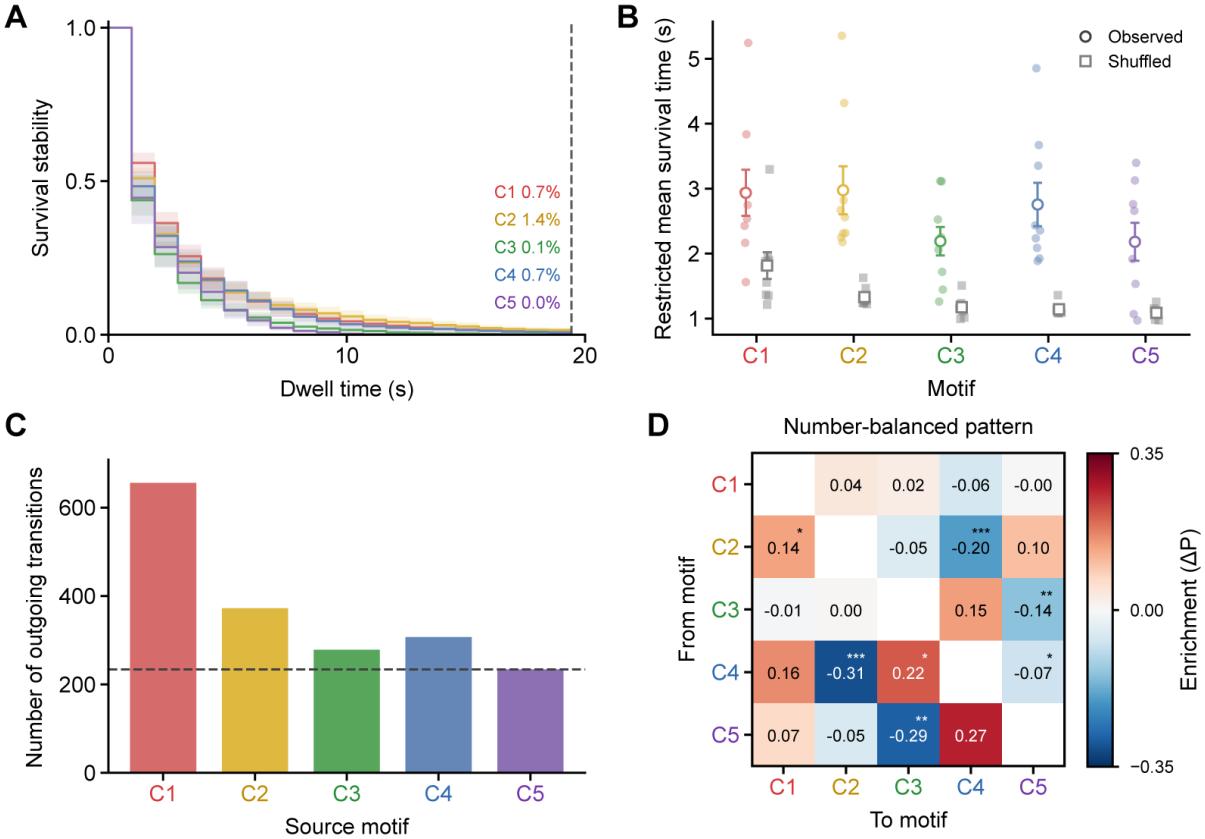
Laminar motifs are stable and form stable transition patterns (A) Survival stability of motifs C1-C5. Vertical dashed line indicates the cutoff for eligible motif runs, 20 snapshots, equivalent to 19.4 seconds. The labels adjacent to the dashed line annotate the percentages of motifs that exceed the duration cutoff. (B) Restricted survival time for eligible motif runs (n = 9 mice). (C) Numbers of outgoing transitions from source motifs C1-C5 used in **Figure 3B**. Horizontal dashed line indicates the minimum number of outgoing transitions (from C5). (D) Transition enrichment pattern compared to null probability after balancing the numbers of eligible transitions from source motifs C1-C5 to the minimum number in (C) (balancing was performed using 10,000 resamples, values show median t statistics and p values; C2→C1, t(8) = 2.72, p = 0.0264; C2→C4, t(8) = −7.72, p = 5.64×10^-5^; C3→C5, t(8) = −3.89, p = 0.0046; C4→C2, t(8) = −13.01, p = 1.15×10^-6^; C4→C3, t(8) = 2.36, p = 0.0456; C4→C5, t(8) = −2.92, p = 0.0193; C5→C3, t(6) = −5.40, p = 0.00167).

**Supplemental Figure 6.**
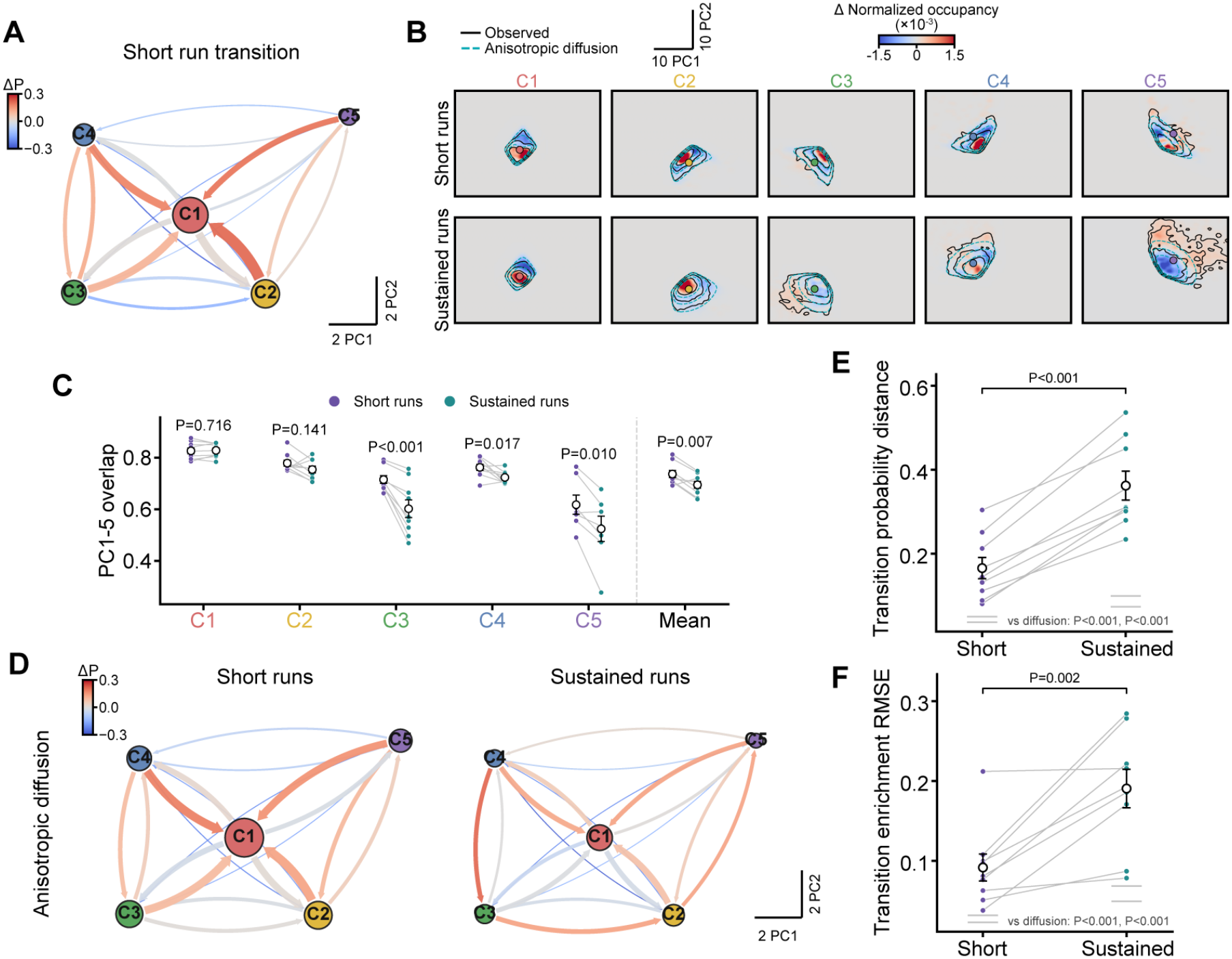
Sustained motif runs show greater departures from diffusion dynamics than short runs (A) Transition flow of short (1-2 snapshots) motif runs. (B) Normalized motif distribution relative to diffusion model prediction projected to PC1-2 space for visualization. The inner, middle, and outer contours enclose approximately 50%, 80%, and 95% of each motif’s occupancy probability, respectively. (C) Overlap between observed and diffusion-modeled motif distribution in PC1-5 space for short and sustained runs (C1, t(8) = 0.38, p = 0.716; C2, t(8) = −1.63, p = 0.141; C3, t(8) = −5.24, p = 0.000781; C4, t(8) = −3.01, p = 0.0167; C5, t(6) = −3.67, p = 0.0105; Short vs Sustained mean, t(8) = −3.61, p = 0.00684). (D) Transition flow for diffusion-modeled short (left) and sustained (right) motif runs. (E) Difference in transition probability matrices between observed and diffusion-modeled data for short and sustained runs. Gray horizontal lines indicate the null 95% CI (Short runs 0.166 ± 0.025 vs Sustained runs 0.362 ± 0.034, t(8) = 10.30, p = 6.82×10^-6^; short-run null interval, [0.0370, 0.0503]; sustained-run null interval, [0.0740, 0.0997]). (F) Difference in transition enrichment matrices between observed and diffusion-modeled data for short and sustained runs. Gray horizontal lines indicate the null 95% CI (Short runs 0.0918 ± 0.0169 vs Sustained runs 0.1906 ± 0.0241, t(8) = 4.41, p = 0.00224; short-run null interval, [0.0232, 0.0320]; sustained-run null interval, [0.0495, 0.0685]).

**Supplemental Figure 7.**
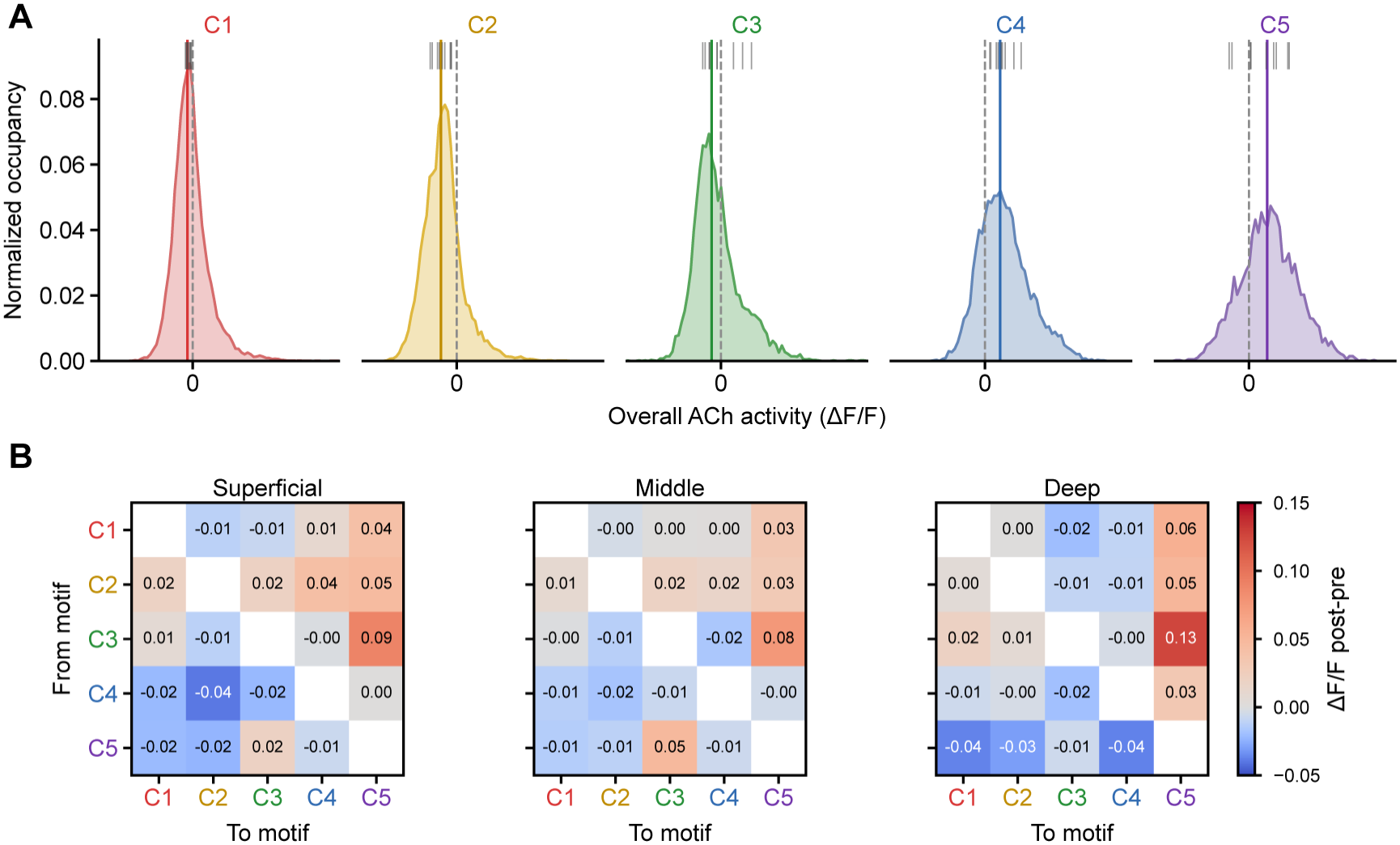
Transitions are accompanied by distinct layer-specific fluorescence changes (A) Normalized motif occupancy in relation to overall depth-averaged ACh activity. Solid vertical colored lines indicate the average of overall depth-averaged ACh activity in each motif. Short gray vertical lines indicate the averages of individual animals. (B) Fluorescence changes in the superficial, middle, and deep laminae after transitions relative to pre-transition levels.

**Supplemental Figure 8.**
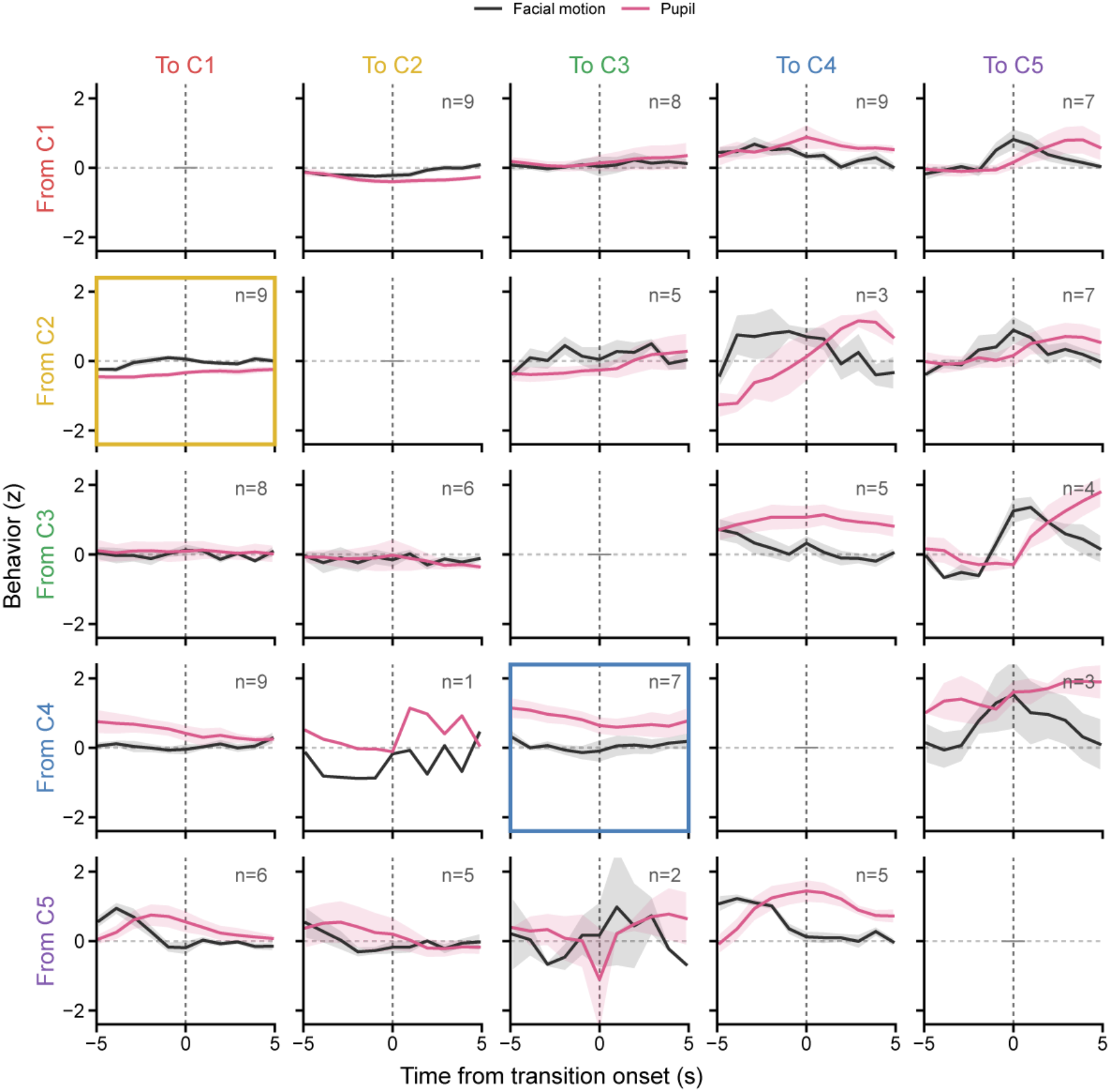
Transitions are accompanied by distinct profiles of facial motion and pupil changes Averaged z-scored facial motion and pupil area aligned to transition onsets. Yellow and blue boxes highlight the significantly favored transitions in **Figure 3**.

**Supplemental Figure 9.**
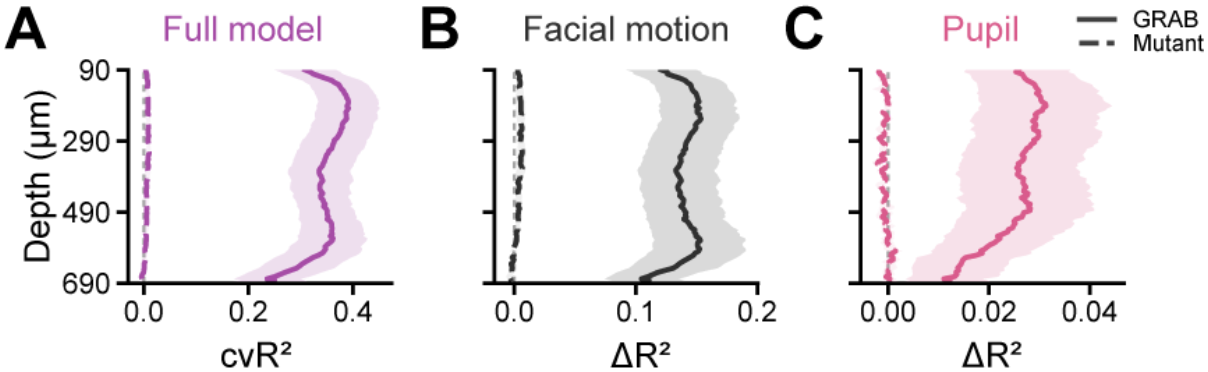
The predictive powers of facial motion and pupil fluctuations are structured across imaged depth (A) Cross-validated variance explained by a full behavioral model using facial motion and pupil fluctuations across imaged depth. Shading indicates animal-level s.e.m. (B) Cross-validated unique contribution of facial motion across imaged depth. (C) Cross-validated unique contribution of pupil fluctuations across imaged depth.

**Supplemental Figure 10.**
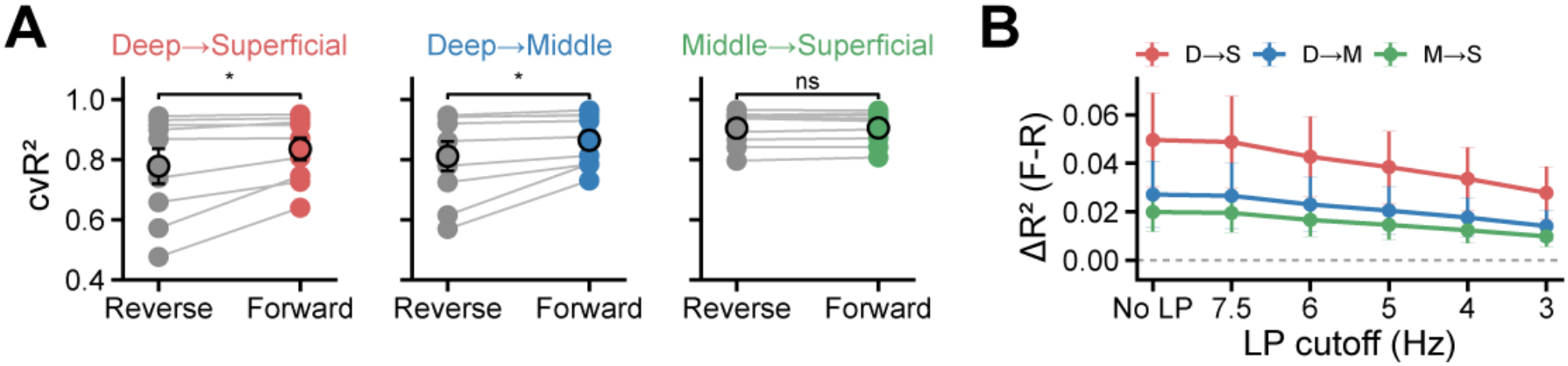
Deep-layer ACh activity predicts superficial- and middle-layer activity better than the reverse (A) Variance explained in fluorescence activity of each layer by that of another layer compared to reverse prediction. Left, predicting superficial fluorescence with deep fluorescence (forward vs reverse, t(8) = 2.509, p = 0.0364). Middle, predicting middle fluorescence with deep fluorescence (forward vs reverse, t(8) = 2.403, p = 0.0430). Right, predicting superficial fluorescence with middle fluorescence (forward vs reverse, t(8) = 0.311, p = 0.764). (B) Difference in variance explained between forward and reverse prediction in three pairs after applying a low-pass filter at 7.5 Hz, 6 Hz, 5 Hz, 4 Hz, and 3 Hz.

